# Composition and organization of the apical complex in *Perkinsus chesapeaki* reveals its pre-apicomplexan origin

**DOI:** 10.64898/2026.12.07.771318

**Authors:** Nicolas Dos Santos Pacheco, Scott A. Chisholm, Alice Brinkworth, Victor Flores, Sara Chelaghma, Josie L. Ferreira, Ross F. Waller

## Abstract

*Perkinsus* species are marine parasites that cause high mortalities in wild and farmed bivalves worldwide, with major ecological and economic consequences. Although they are more closely related to the largely free-living dinoflagellates than to the parasitic apicomplexans, perkinsids possess an apical complex similar to the one that apicomplexans use to invade host cells. *Perkinsus*, therefore, offers a unique window into the origin and evolution of this structure, and how it might have contributed to the independent transitions to parasitism seen throughout the Myzozoa. The perkinsid apical complex, however, has been described almost exclusively at the ultrastructural level, and its molecular composition and function remain unknown. Here, we optimized in vitro zoosporulation of *Perkinsus chesapeaki* to purify its apical complex-bearing zoospores. Cryo-electron tomography revealed new structural detail of this apparatus, and differential proteomics across four life stages defined the zoospore-specific proteome, including candidate apical complex effector proteins. Spatial proteomics assigned 4499 proteins to 24 subcellular niches and resolved four zoospore-specific clusters with hallmarks of apical complex compartments. Combining orthology, functional annotation and structural homology, we identify a molecular machinery that shares many common properties with the apicomplexan apical complex.

## INTRODUCTION

Perkinsozoa is a phylum of parasitic protists that form a sister group to the free-living dinoflagellates, and together with the medically important apicomplexan parasites they constitute the Myzozoa clade (Waller and Carruthers 2024) **(Fig. 1a)**. Perkinsids infect a wide range of hosts from molluscs and dinoflagellates to fish and freshwater tadpoles (Itoiz *et al*. 2021). Very little is known, however, about the cell biology of these parasites. *Perkinsus*, the best-studied genus, infects economically and ecologically important bivalve molluscs such as oysters, clams and mussels (Dungan 2020, Seitz *et al*. 2023). Increasing sea surface temperatures associated with climate change have enhanced both infection intensity and the geographic distribution of *Perkinsus*, enabling its expansion into higher latitudes (Ford and Chintala 2006, Smolowitz 2013).

**Figure 1:**
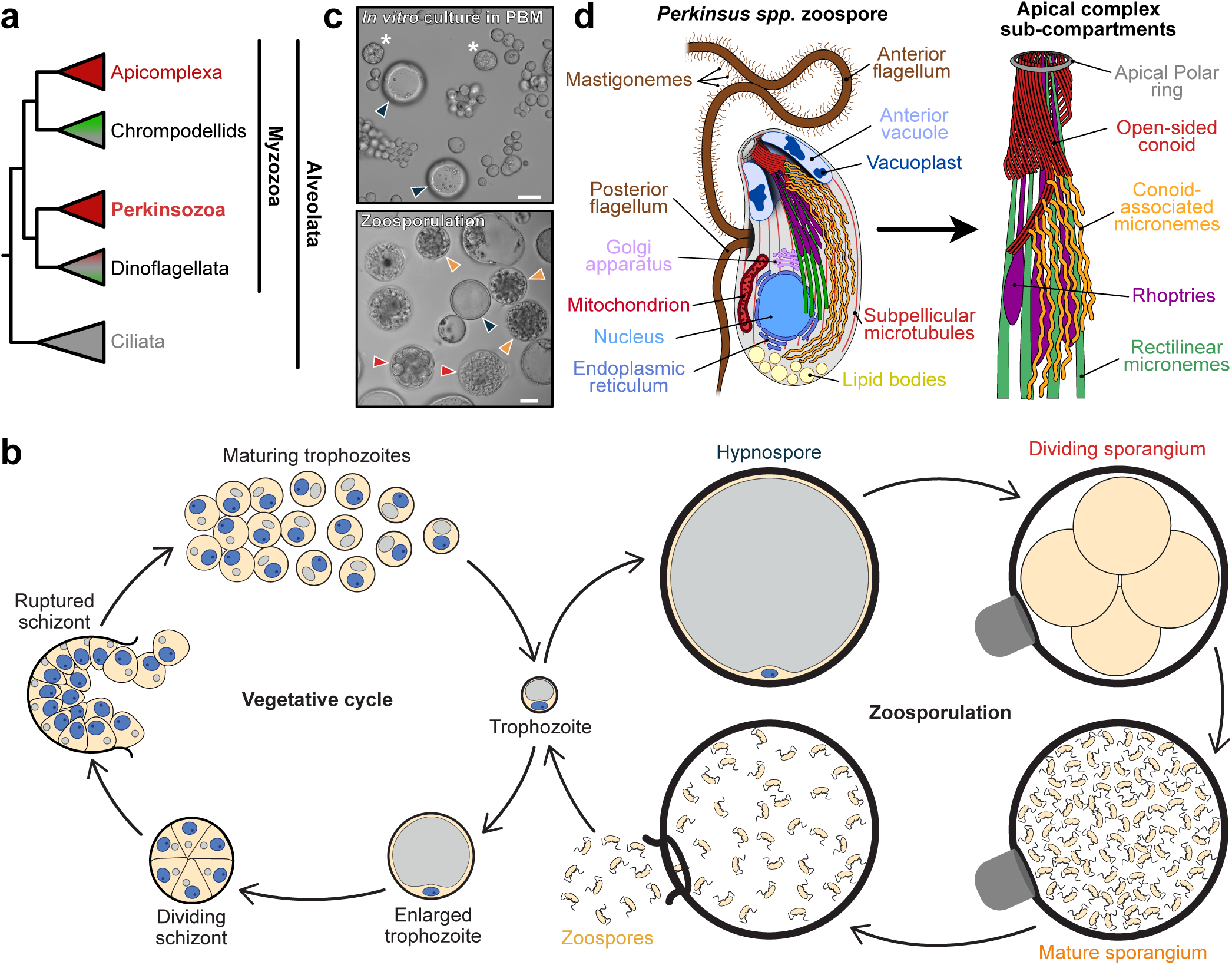
Phylogenetic position and life cycle of *Perkinsus spp.* **a** - Simplified phylogeny of the Alveolata superphylum and the position of Perkinsozoa within it. Assigned colours reflect the trophic lifestyle: red for parasitic, green for photosynthetic and grey for heterotrophic. **b** - Schematic of *Perkinsus* spp life cycle. **c** - Representative images of the different life stages of *Perkinsus chesapeaki* in culture. Asterisks = schizonts. Dark blue arrowhead = Hypnospore. Red arrowhead = dividing sporangium. Orange arrowhead = mature sporangium. **d** - Schematic of the main zoospore organelles and its apical complex sub-compartments.

Understanding *Perkinsus* pathogenesis requires examining how these parasites initiate infection, and the different cell types involved (Sunila *et al*. 2001). In general, infection of filter-feeding bivalves starts with the parasite being actively taken up by its host, and phagocytosis by haemocytes has been the most studied route of infection (Tasumi and Vasta 2007). Once inside a haemocyte, the parasite resists oxidative killing and proliferates as schizonts which give rise to numerous trophozoites (Anderson 1999, Schott *et al*. 2003, Schott *et al*. 2019) **(Fig. 1b-c)**. In some cases, these rapid divisions lead to the release of the parasite from the host cell, followed by growth in the interstitial tissue. As infection intensity increases and hosts become moribund, chemical cues from tissue decay trigger trophozoites to differentiate into dormant, thick-walled hypnospores (Casas and La Peyre 2013). Following host death, hypnospores transition into sporangia that form and release hundreds of biflagellated zoospores (Perkins and Menzel 1966, Azevedo *et al*. 1990, Auzoux-Bordenave *et al*. 1995, McLaughlin *et al*. 2000, Casas *et al*. 2004). Zoospores generated in vitro are capable of reverting to vegetatively growing stages (Kleinschuster *et al*. 1994, Dungan and Reece 2006, Gajamange *et al*. 2020) suggesting a completion of the parasite’s lifecycle and infection. To date, infection has mainly been studied as the uptake and phagocytosis of vegetative stages by host cells, and the role of the zoospore and its specialised structures remains poorly understood (Villalba *et al*. 2004, Wang *et al*. 2018).

A conspicuous feature of *Perkinsus* zoospores is an apical complex, similar in appearance to the one found in, and the namesake of, apicomplexan parasites. This similarity historically led to *Perkinsus* being erroneously placed within the Apicomplexa (Siddall *et al*. 1997). In apicomplexans, the apical complex is key to their parasitic lifestyle by enabling active host cell invasion and subversion (Dos Santos Pacheco *et al*. 2020). It is composed of an apical cone of tubulin fibres called the conoid that is used as a funnel for secretory organelles called micronemes and rhoptries which release essential molecular effectors for interaction with the host (Tomley and Soldati 2001, Ben Chaabene *et al*. 2021). The *Perkinsus* apical complex has been described as consisting of a ‘pseudoconoid’ (or open-sided conoid) associated with up to three distinct types of membrane-bound organelles called conoid-associated micronemes, rectilinear micronemes and rhoptries **(Fig. 1d)** (Perkins 1976, Azevedo 1989, Perkins 1996, Blackbourn *et al*. 1998, McLaughlin *et al*. 2000, Coss *et al*. 2001). Not all three organelle types have been described in every species, and given the uncertain or erroneous species identification in several early studies, it remains unclear how conserved this repertoire is across the genus. Despite being given names based on apicomplexan’s organelles, their biogenesis, composition and function are unknown. In the related perkinsozoan *Parvilucifera*, zoospores actively penetrate their dinoflagellate hosts using their apical pole (Jeon *et al*. 2018), suggesting that the apical complex mediates invasion within this phylum too. However, whether *Perkinsus* zoospores use their apical complex in a similar manner still remains to be determined, and whether this feature is truly homologous to that of apicomplexans requires identification of its molecular components.

In this study, we sought to resolve the composition of the *Perkinsus* apical complex to illuminate its potential functions and determine to what extent this machinery is shared with the apical complex of apicomplexans. To address these questions, we optimized in vitro culture conditions enabling the purification of the different life stages of *Perkinsus chesapeaki*, including the apical complex-bearing zoospores. We then combined cryo-ET with comparative and spatial proteomics to define the structure and molecular composition of this apparatus.

## RESULTS

### Optimization of the in vitro zoosporulation and subsequent zoospore purification

The oyster-infecting *Perkinsus marinus* is the best-studied model of this genus, but it is known for being unable to form zoospores in vitro (Perkins 1996). However, *Perkinsus chesapeaki*, that infects soft-shell clam (Valiulis and Mackin 1969, McLaughlin and Faisal 1998), zoosporulates spontaneously in defined culture media (Kleinschuster *et al*. 1994, McLaughlin and Faisal 1998, Burreson *et al*. 2005). Therefore, we first sought to establish efficient and reliable zoosporulation and zoospore purification protocols for *P. chesapeaki* **(Fig. 2)**. Unlike vegetative stages that can be easily grown in PBM (*Perkinsus* Broth Medium), hypnospore differentiation can be induced by a transition from PBM to Lipid concentrate and Yeast extract Medium (LpcYM). The lipid concentration of LpcYM has been shown to be critical for hypnospore formation and subsequent zoosporulation in *Perkinsus olseni* (Maeda *et al*. 2021). We therefore tested LpcYM with 2% or 4% (v/v) lipid concentrate on *P. chesapeaki* trophozoites and observed the formation of hypnospores with large lipid droplets at their periphery **(Supplementary Fig. 1a)**. LpcYM-treatment without lipid concentrate resulted in only a few cells transitioning to hypnospores, which lacked the observable lipid droplets, and a high fraction of dead cells. We then tested which subsequent culture medium treatment was most efficient at inducing zoosporulation. We compared Filtered Artificial Sea Water supplemented with 2% lipid concentrate (FASW-2LC), previously shown to elicit robust zoosporulation in vitro in *P. olseni*, with PBM, which can induce spontaneous zoosporulation of *P. chesapeaki* (Maeda *et al*. 2022). Cells pre-incubated in lipid-free LpcYM predominantly reverted to vegetative growth, developing into enlarged trophozoite-like cells rather than zoosporulation-committed sporangia **(Fig. 2a)**. Cells pre-incubated in LpcYM 2% or 4% showed no signs of zoosporulation in FASW-2LC after 7 days. In PBM, roughly 60% of cells pre-incubated in LpcYM 2% initiated zoosporulation, compared with 50% for LpcYM 4%, a condition in which 20% of cells also appeared to revert to vegetative growth. From those observations we concluded that zoospore formation is more reliably and robustly achieved by first inducing hypnospore formation in LpcYM 2% and then inducing zoosporulation in PBM.

**Figure 2:**
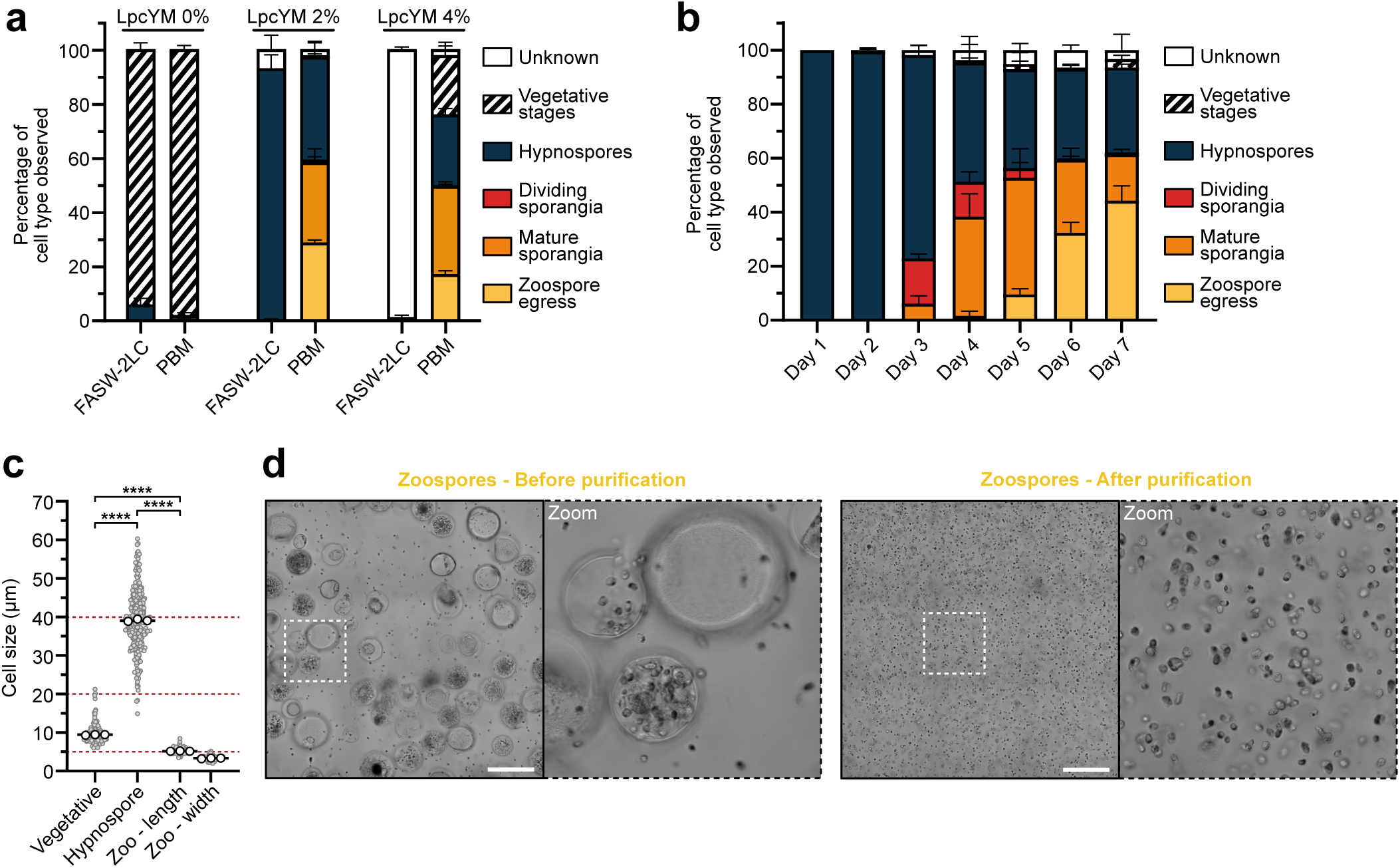
Optimization of *P. chesapeaki* zoosporulation in vitro. **a** - Abundance of the different *P. chesapeaki* cell stages observed after 48 hours of hypnospore formation in LpcYM of different lipid concentrations (0-2-4%) followed by 7 days of zoosporulation induction in FASW or PBM. Mean ± SD of three independent experiments are presented. **b** - Time-course of the different *P. chesapeaki* cell stages abundance observed during the 7 days of zoosporulation in PBM (following 48h in LpcYM 2%). Mean ± SD of three independent experiments are presented. **c** - Average size measurement of the main life stages of *P. chesapeaki*. Dotted red lines represent the cutoff sizes of sieves used for subsequent purification. Mean ± SD of cell sizes from three cultures are presented. Unpaired Welch’s t-test (p < 0.0001) was performed for three comparisons. **d** - Representative brightfield images of zoospores before and after sized-based purification. Scale bars = 100 µm.

With this in vitro zoosporulation procedure established, we characterized the chronology of zoosporulation following induction to identify the optimal window for zoospore harvest **(Fig. 2a)**. The first cells undergoing zoosporulation appeared at day 3 post-induction. The fraction of zoosporulating cells began to plateau at day 5, when the first signs of zoospore egress could be observed. The fraction of egressed zoospores then steadily increased over time, reaching roughly 75% of the zoosporulating cells, with a quarter unable to egress from their sporangium. With early-egressed zoospores either dying or starting to convert back to vegetative stages after day 7, we concluded that the window between day 5 and 7 was the best suited for zoospore harvest. We noted that parasites maintained in continuous vegetative growth showed reduced zoosporulation efficiency over time **(Supplementary Fig. 1a)**. Because zoospores can revert into vegetatively growing cells in vitro (Gajamange *et al*. 2020), we hypothesize that re-establishing a culture from purified zoospores might reset any possible adaptations. Indeed, cultures derived from zoospores of poorly zoosporulating cultures regained high zoosporulation efficiency **(Supplementary Fig. 1b)**.

To investigate how the zoospores are compositionally and metabolically different from the other *Perkinsus* developmental stages (see proteomic section below), we sought a method to purify the four key life stages: the vegetative trophozoite stage, the dormant hypnospore, the dividing sporangium, and the free-swimming zoospore. We measured each cell type’s dimensions: vegetative stages had a mean diameter of 9.5 ± 2.3 µm, hypnospores measured 39.1 ± 8.1 µm (this also corresponds to sporangium dimension as no size change occurs during zoosporulation), and the kidney-shaped zoospores measured 5.3 ± 0.7 µm in length and 3.4 ± 0.5 µm in width **(Fig. 2c)**. Given these dimensions, free-swimming zoospores could be separated from hypnospores and sporangia using successive sieves of 40, 20 and 5 µm **(Fig. 2d)**, and vegetative stages could be separated from the few spontaneous hypnospores formed in PBM using 40 then 20 µm sieves **(Supplementary Fig. 1c)**. Hypnospores needed no filtration, as their transition upon induction is synchronous and highly efficient in LpcYM 2%. Finally, sporangia induction lacks tight synchronicity, therefore, this fourth sample was a mix of hypnospores, sporangium undergoing zoosporulation and sporangium containing fully formed zoospores. Despite this heterogeneity, this fourth sample captures the fast transition from hypnospore to zoospore **(Supplementary Fig. 1b)**.

### High-resolution imaging of *Perkinsus* apical complex

The foundational ultrastructural studies of the *Perkinsus* zoospore conducted from the 1960s to the 2000s were restricted to thin-section transmission electron microscopy (TEM) that offered tantalising, but limited insight into the ultrastructure of the apical structures and their positional relationship to each other (Perkins 1976, Azevedo 1989, Perkins 1996, Blackbourn *et al*. 1998, McLaughlin *et al*. 2000, Coss *et al*. 2001). Here we used both ultrastructure expansion microscopy (U-ExM) and cryo-electron tomography (cryo-ET) to enable a high-resolution understanding of these structures and their comparison to the apical complex of apicomplexan parasites.

First, we adapted U-ExM for *P. chesapeaki* zoospores to capture the organisation of major cell structures within the full cell volume (Gambarotto *et al*. 2019). By staining with a fluorophore-conjugated N-Hydroxysuccinimide (NHS) ester (M’Saad and Bewersdorf 2020) many components of the apical structures were clearly visible, as well as the position of the nucleus, and staining voids representing the anterior vacuole and posterior lipid droplets **(Fig. 3a, Supplementary Fig. 2a, and Supplementary Movie 1)**. Strongly stained linear structures converged on the apex, resembling either rhoptries (with a swollen posterior bulb) or the previously described rectilinear micronemes (without bulb). Because both were stained with equal intensity and the bulb was sometimes unresolved, the two were difficult to distinguish. Conversely, conoid-associated micronemes (CaM) were not readily visible by NHS-ester staining **(Fig. 3a-b, Supplementary Fig. 2a-b, and Supplementary Movie 1-2)**. Co-staining for acetylated tubulin showed a basket of subpellicular microtubules (SPMTs) emerging from the apical pole and extending approximately three quarters of the cell length. The open-sided conoid was also clearly labelled, as well as some internal microtubules (IMTs) distinct from the SPMTs. The open-sided conoid was also observable by NHS staining, and the rhoptries/micronemes were seen to enter this structure and associate closely with it **(Fig. 3a and Supplementary Fig. 2a)**. Overall, U-ExM allowed light microscopy imaging of *Perkinsus* at high-resolution showing the coordination of these major apical structures within the entire cell volume.

**Figure 3:**
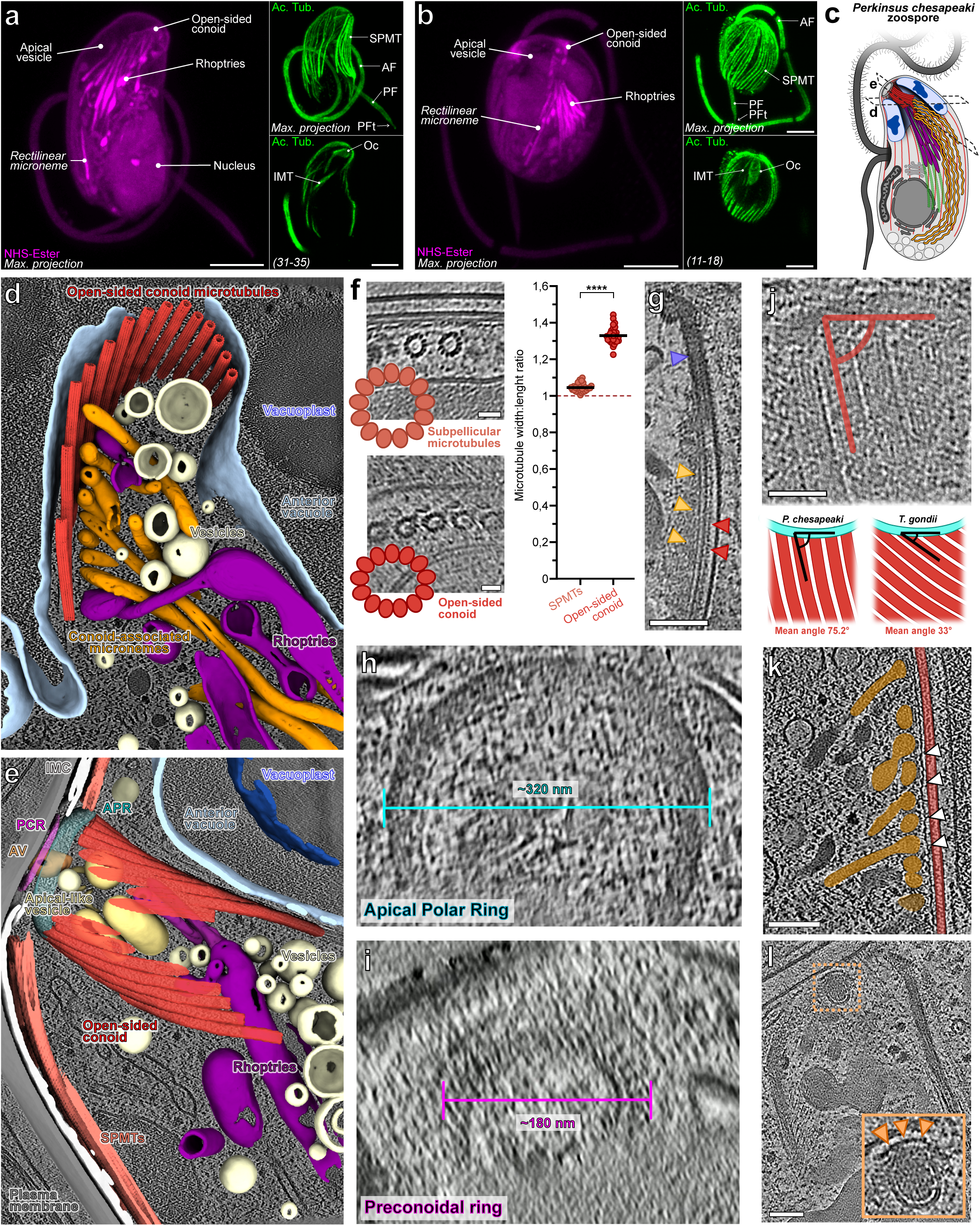
**High-resolution microscopy reveals the fine details of *P. chesapeaki* apical complex**. **a and b** - U-ExM of two *P. chesapeaki* zoospore stained with NHS-Ester and an anti-acetylated tubulin antibody. Maximum projection (full Z-series) of 70 slices or a selected range of slices (31-35, or 11-18) are presented. Scale bars = 5 µm. AF = anterior flagellum; IMT = intracellular microtubules; Oc = open-sided conoid; PF = posterior flagellum; PFt = posterior flagellum tapering point; SPMT = subpellicular microtubules. **c** - Diagram of *P. chesapeaki* zoospore showing the plane in which lamellae were cut for tomograms in panels d and e. **d** - Segmentation of a tomogram near the base of the open-sided conoid. **e** - Segmentation of a tomogram through the apical end. **f** - Tomographic slice through transverse cross-section of subpellicular microtubules (SPMTs) (top) and open-sided conoid microtubules (bottom). Scale bar = 25 nm. Measurement of the width-to-length ratio calculated for 31 individual microtubules is presented. Perfect circular shape would equate to a ratio of 1. Unpaired Welch’s t-test (p < 0.0001). **g** - Tomographic slice through a single conoidal microtubule in longitudinal section. Red arrows point to luminal density, yellow arrows point to a thick, electron dense network of fibers on the inside of the conoid and purple arrow points to a density which fills the conoid microtubules at its apical end. Scale bar = 50 nm. **h** - Tomographic slice through a putative APR. Mean diameter of three APRs shown. **i** - Tomographic slice through a putative PCR. Mean diameter of three PCRs shown. **j** - Tomographic slice through the edge of a conoid showing the conoid microtubules in longitudinal section. Angles between APR and conoid microtubules were measured in 3 conoids (range between 63° and 81°). Scale bar = 50 nm. **k** - Tomographic slice along a conoidal microtubule (red) with densities (white arrowhead) linking to the conoid-associated-micronemes (orange). Scale bar = 50nm. **l** - Tomographic slice through the centre of an open-sided conoid highlighting the apical vesicle and associated densities (orange arrows). Inserts show close up of the area highlighted in orange. Scale bar = 100 nm.

To enable high-resolution imaging of the apical structures, we employed cryo-electron tomography (cryo-ET), a technique that led to landmark discoveries about the equivalent structures in apicomplexans (Theveny *et al*. 2022). Purified zoospores were vitrified on EM grids as a cell monolayer before cryo-FIB-milling of lamellae and imaging **(Supplementary Fig. 2b)**. Low magnification overviews of the lamellae revealed the long membrane-bound organelles converging on the open conoid **(Supplementary Fig. 2c)**. Over 300 tomograms were collected, 30 of which contained sections through the apical complex, providing a high-resolution 3D view of its features **(Fig. 3c-e, Supplementary Fig. 2d-e, and Supplementary Movie 3-4)**.

The open-sided conoid is revealed to consist of closed microtubules. Moreover, and unlike the SPMTs, these microtubules have an elliptical cross-section: elongated in the plane of the conoid and flattened perpendicular to it **(Fig. 3f)**. Additionally, the conoidal microtubules showed distinct luminal densities throughout their length and at their tips, as well as an intricate network of fibrous densities extending into the conoid lumen **(Fig. 3g)**. The apex of the conoid sits within an apical polar ring (APR), ∼320 nm in diameter, that defines the minus end of the subpellicular microtubules, as has been reported before (Perkins 1976). However, a second, previously undescribed ring was observed above the open-sided conoid. This highly ordered ring was ∼180 nm in diameter and resembles the preconoidal rings (PCRs) seen in apicomplexans **(Fig. 3h-i)** (Gui *et al*. 2023, Sun *et al*. 2024). *P. chesapeaki* conoidal microtubules insert at approximately 75° relative to the transverse plane of the APR. This is considerably wider than the shallow ∼33° angle of the tightly twisted fibres of *Toxoplasma gondii* closed conoid **(Fig. 3j)** (Gui *et al*. 2023).

The lumen of the open conoid is crowded with multiple distinct membranous compartments. Conoid-associated micronemes are tethered in an ordered linear array to the inner surface of the conoidal microtubules, with observable densities linking the two structures **(Fig. 3d and 3k)**. The second, larger linear organelles show the classical swollen bulb and thin necks of rhoptries, that extend right to the cell tip through the open-sided conoid **(Fig. 3d-e)**. Multiple empty vesicles of unknown identity also occur within the conoid and posterior to it. Additionally, a single, conspicuous apical vesicle was consistently observed at the tip of the *Perkinsus* apical complex **(Fig. 3e, 3l and Supplementary Fig. 2f)**. This apical vesicle had a distinctive internal content and was associated with a linear external density on the side facing the plasma membrane at the parasite apex. This feature shows conspicuous similarity to the apical vesicle seen in apicomplexans parasites that plays a key role in rhoptry secretion (Aquilini *et al*. 2021, Mageswaran *et al*. 2021, Martinez *et al*. 2022).

Overall, these high-resolution data of *P. chesapeaki* highlighted its highly organised and intricate apical complex which shares many features with apicomplexans as well as possessing some unique structures.

### Stage-specific quantitative proteomics uncovers zoospore-specific signatures and potential apical complex components

To better understand the developmental changes leading to zoosporulation and identify candidate proteins of the apical complex, we performed comparative proteomics on the four cell stages **(Fig. 4a)**. Across these samples we detected 15833 different proteins **(Fig. 4b)** with almost 7000 proteins detected in all four cell stages, forming a large core of universally expressed proteins **(Fig. 4c)**. Of the purified cell stages, the zoospore stage recorded a high level of protein diversity with 12856 expressed proteins, reflecting the high complexity of the zoospore cell, including its apical complex. This included 1804 stage-specific proteins with a further 2586 shared only with the zoosporulating sporangia sample. By comparison the vegetative trophozoites recorded 10060 proteins (297 stage-specific) and the hypnospores 8699 proteins (276 stage-specific). To understand the molecular changes accompanying the transitions from vegetative trophozoites to zoospores, we performed pairwise comparisons of consecutive stages, assessing the abundance of proteins detected in both stages as well as proteins exclusive to one stage or the other. Because these comparisons involve purified populations of markedly different cell types, we applied a stringent 4-fold change threshold to classify proteins as up- or downregulated. We first compared the vegetative stage with hypnospores where 1062 proteins were either upregulated (382) or exclusive to hypnospores, versus 2869 proteins enriched in the vegetative form (828 upregulated, 2041 exclusive) **(Supplementary Fig. 3a)**. GO term enrichment analysis of the upregulated and hypnospore-specific proteins pointed to transmembrane transport and lipid biosynthesis as the main upregulated processes in this stage, consistent with the cell enlargement and probable nutrient accumulation during hypnospore formation and dormancy **(Supplementary Fig. 3b)**.

**Figure 4:**
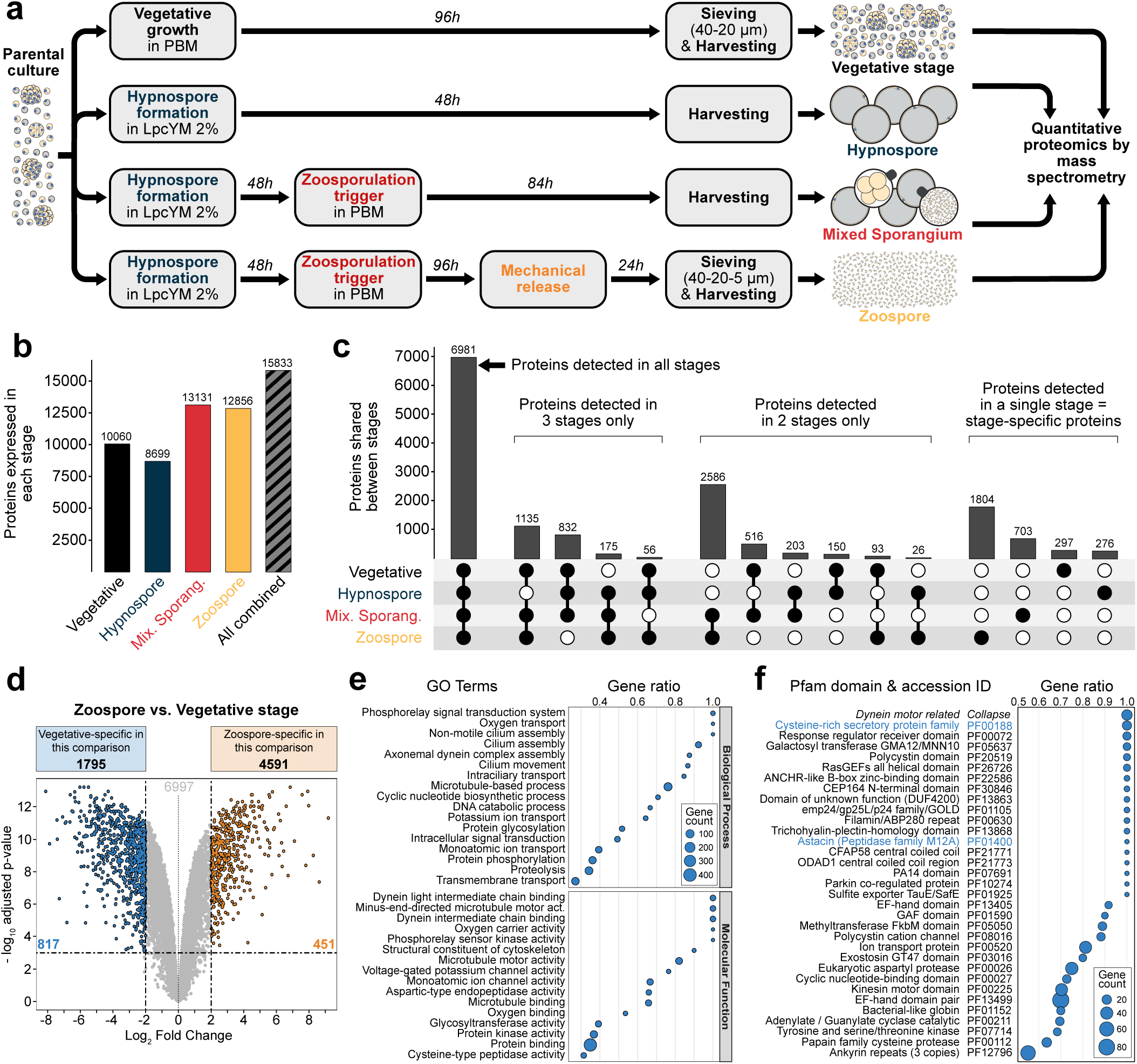
**Stage-specific quantitative proteomics**. **a** - Workflow for the production and purification of four main stages in *Perkinsus*. **b** - Number of proteins detected in each of the four stages analysed. The last column represents the total number of proteins with all stages combined. Mix. Sporang. = mixed sporangium. **c** - Upset plot displaying the number of shared and unique proteins across the four *Perkinsus* cell stages. Black circles and vertical lines between the rows represent the corresponding intersection. **d** - Volcano plot for the zoospore versus vegetative stages comparison. Number of significantly upregulated proteins in zoospore compared to vegetative stages is indicated in orange. Number of significantly downregulated proteins is indicated in blue. Grey represents genes with no significant difference above 4-fold changes. The number of stage-specific proteins found in one stage but not the other is indicated above the plot. **e and f** - Bubble plot of GO enriched terms (e) or Pfam domains (f) for zoospore signature proteins (zoospore-specific and significantly upregulated proteins) in the zoospore versus vegetative stage comparison. X-axis represent the proportion of enrichment. Bubble size indicates the number of genes for each terms. For **f**, all dynein related Pfam domains were collapsed into a single term for presentation.

We then compared the hypnospores with the mixed sporangium stage where this transition corresponded to 5956 upregulated proteins in sporangia **(Supplementary Fig. 3c)**. This dramatic difference is consistent with the contrast in cellular complexity between the dormant hypnospore and the rapidly dividing sporangium. GO term enrichment of the sporangium-characterising proteins was dominated by terms related to flagellar assembly, microtubule cytoskeleton, together with DNA replication and chromosome organisation **(Supplementary Fig. 3d)**, mirroring the two defining events of this stage: genome duplication and formation of zoospores.

Finally, to define the zoospore’s molecular signature and identify candidate components of its apical complex, we compared zoospores to the vegetative stage, the proliferative baseline of the organism, rather than to the mixed sporangium, which already contains developing and some fully formed zoospores **(Fig. 4d)**. These data identified 5042 zoospore-enriched proteins. GO terms enrichment of these changes were dominated by flagellar apparatus and microtubule motor machinery related terms **(Fig. 4e)**. Terms related to sensing, signal transduction and ion-channel were also enriched, along with, to a lesser extent, proteolytic activities-related terms (aspartic- and cysteine-type peptidases for example).

As GO terms can be too general to resolve the divergent biology of non-model organisms, we also performed enrichment analysis on Pfam domains in our zoospore-vegetative stage comparison **(Fig. 4f)**. In addition to domains associated with flagellar function, sensing and signalling, this analysis revealed ‘cysteine-rich secretory proteins’ as strongly enriched. These belong to the CAP (Cysteine-rich secretory proteins, Antigen 5, and Pathogenesis-related 1 proteins) superfamily of often-secreted glycoproteins, implicated in processes ranging from plant–pathogen interactions (Wang *et al*. 2020, Zhong *et al*. 2026) to effectors in reptile venoms (Yamazaki and Morita 2004, Tadokoro *et al*. 2020). Of the 23 CAP-domain proteins encoded in the *P. chesapeaki* genome, 19 were detected in our experiment, all predominantly in zoospores, with some also at lower levels in the mixed sporangium **(Supplementary Fig. 3e)**. All but one are predicted to carry a signal peptide, and roughly half are additionally predicted to associate with membranes via a transmembrane domain or a GPI anchor. These features make the CAP-proteins strong candidates for secretion at the parasite surface or into the host, potentially via the apical complex. Similarly, enrichment was seen for papain-like cysteine protease and eukaryotic aspartyl protease domains, as well as astacins which are secreted or membrane-bound zinc-dependent metallopeptidases involved in digestion, tissue turnover and differentiation (Gomis-Ruth and Stocker 2022) **(Fig. 4f)**. Of the 8 astacin-domain containing proteins encoded in the *P. chesapeaki* genome, 6 were detected in the zoospore stage, with one also detected in sporangium stage at lower levels **(Supplementary Fig. 3e)**. All 8 carry a predicted signal peptide, and 4 additionally possess a predicted C-terminal transmembrane domain, making them, like the CAP-domain proteins, candidate secreted components of *Perkinsus* apical complex. A direct comparison of zoospores with the mixed sporangium recovered similar GO terms, including ion transport, flagellar activity and protease activity **(Supplementary Fig. 3f-g)**, and both CAP and astacin domains remained significantly enriched in the zoospore stage **(Supplementary Fig. 3h)**, highlighting them as a hallmark of mature zoospores.

### Subcellular spatial proteomics of *P. chesapeaki* zoospores resolves the contents of its compartments

To determine the protein compositional organisation of *Perkinsus* zoospores, including that of putative structures of the apical complex, we performed subcellular spatial proteomics on purified zoospores **(Fig. 5a)**. We generated two independent datasets from samples whose treatment differed only in the ion composition of the lysis buffer (one favouring organelle resolution, the other molecular complex resolution) to maximise subcellular resolution in the combined analysis (Trotter *et al*. 2010). For each sample, zoospores were lysed by nitrogen cavitation followed by enrichment of membranes and organelles from the cytosol by centrifugation onto density cushions. These components were then dispersed by ultracentrifugation on a continuous density gradient according to their buoyancy properties. Density fractions were collected, and individual protein abundances for each fraction were determined by quantitative mass spectrometry. Proteins associated with common compartments or subcellular structures will share the same gradient distributions and, therefore, common abundance distribution profiles across these gradients. These common profiles provide evidence for their co-occurrence in the cell.

**Figure 5:**
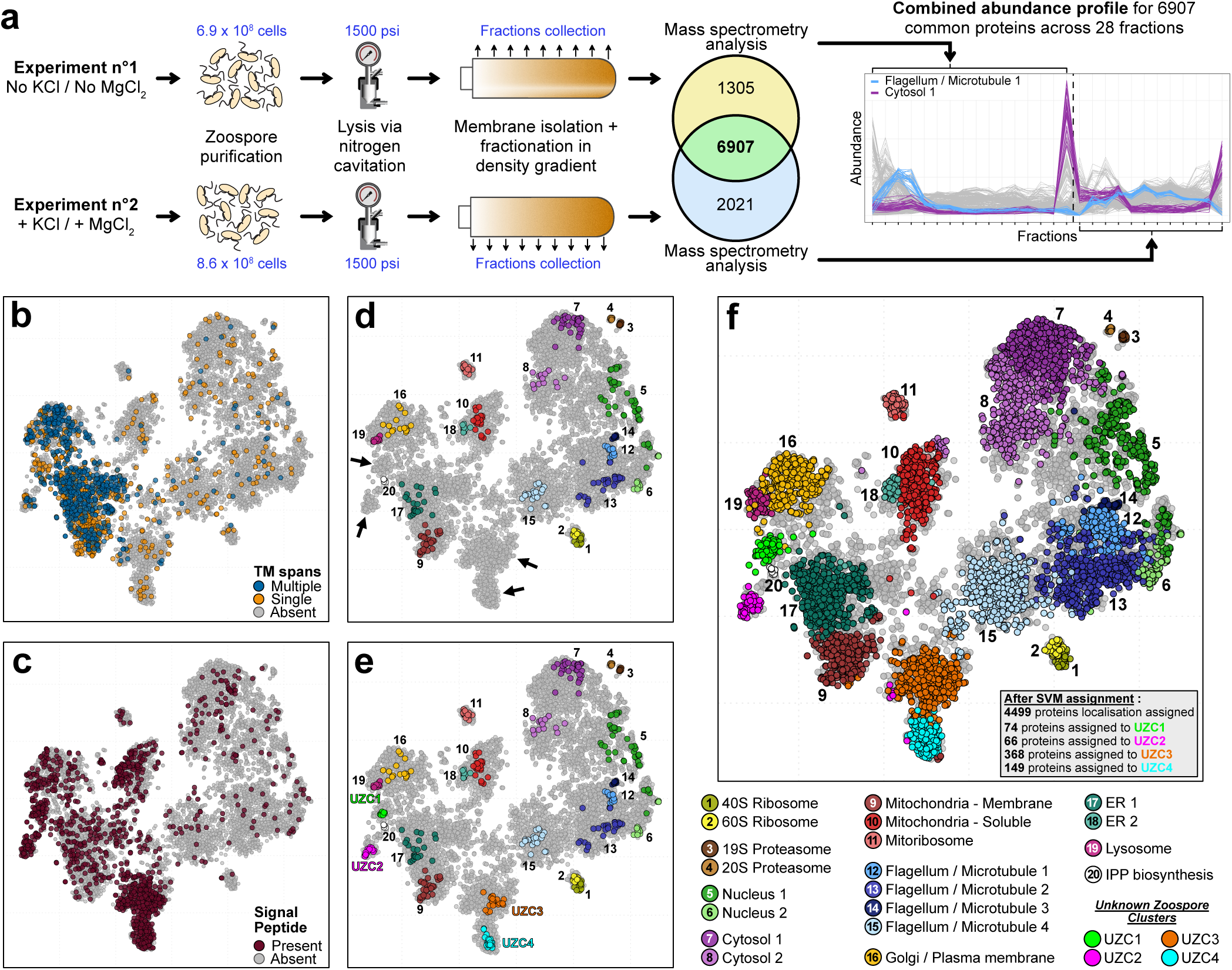
**Spatial proteomics resolves subcellular compartments of *Perkinsus* zoospore**. **a** - Spatial proteomics workflow with the two independent experiments presented. The Venn diagram represents the number of proteins detected in each experiment as well as their overlap. Abundance profiles of select subcellular marker proteins measured across the fractions of the two concatenated experiments are presented on the right. **b** - Predicted number of transmembrane (TM) spans for each protein on the t-SNE projection. **c** - Predicted presence or absence of signal peptide for routing into the endomembrane system, for each protein on the t-SNE projection. **d** - Reference markers plotted on the t-SNE projection. Four clusters of interest, devoid of known markers (Unknown Zoospore Cluster – UZC) are indicated by black arrows. **e** - Full training dataset of reference markers, including ones for the UZCs, plotted on the t-SNE projection. **f** - SVM assignment of proteins to identified clusters. Total number of proteins assigned, and the number of proteins assigned to each of the four UZC is indicated in the text box.

The two experiments quantified the gradient profiles of 8212 and 8928 proteins respectively, of which 6907 proteins were common to both and formed a combined dataset across 28 fractions in total. This coverage represents 53.4% of the zoospore proteome and 43.5% of the all-stage proteome identified by quantitative proteomics. The 28-dimensions dataset was visualised in two dimensions using t-distributed stochastic neighbour embedding (t-SNE) (van der Maaten and Hinton 2008). This projection showed clear, non-random structure, with proteins grouped into multiple apparent clusters **(Supplementary Fig. 4a)**. The unsupervised cluster-detection algorithm HDBSCAN (hierarchical density-based spatial clustering of applications with noise) (Campello *et al*. 2013) applied to the untransformed data confirmed the presence of genuine clusters of proteins represented by the t-SNE projection **(Supplementary Fig. 4b)**.

To test whether these observed clusters in the t-SNE projection reflected expected subcellular organisation, we overlaid protein features indicative of localisation and function. Proteins with one or more transmembrane domain(s) were clearly enriched in distinct regions, separating soluble from membrane-associated compartments **(Fig. 5b)**. Signal peptide-bearing proteins further indicated that multiple niches of the endomembrane system were well resolved **(Fig. 5c)**. We also curated conserved proteins of known location in other eukaryotes to serve as markers of canonical subcellular niches. Marker identification also drew on proteins with domains or functional annotations characteristic of a given compartment, as well as previous spatial proteomes of other parasites (Source Data Table) (Barylyuk *et al*. 2020, Guerin *et al*. 2023, Moloney *et al*. 2023). When projected onto the t-SNE map, these markers divided cleanly among the visible clusters, which together accounted for most of the known compartments and subcompartments of *P. chesapeaki* zoospores, and indicated a highly resolved map **(Fig. 5d and Supplementary Fig. 4c)**. Besides the cytosol and nucleus, the map distinguishes membrane-bound organelles (mitochondrial membrane, endoplasmic reticulum, Golgi apparatus, lysosomes), distinct flagellar and microtubule components (Flagellum/Microtubules 1-4), macromolecular complexes (ribosome, mitoribosome and proteasome) and enzymes of defined metabolic pathways (IPP biosynthesis).

Having mapped most of the zoospore’s known organelles, we turned to the central question of this study: does our spatial proteomics data resolve elements of the apical complex? As the composition of *Perkinsus* apical complex is entirely uncharacterised, we anticipated its compartments to appear as clusters devoid of established markers. Furthermore, if the *Perkinsus* apical complex is composed of secretory compartments as for apicomplexans, enrichment for signal peptide-bearing proteins would be expected. Conspicuously, four large well-resolved clusters **(Fig. 5d, arrows)**, hereafter referred to as Unknown Zoospore Clusters (UZC1-4), matched both of these criteria making them strong candidate apical complex compartments.

To formally assign proteins to both canonical compartments and the UZCs, we completed the training marker set by selecting additional *ad hoc* markers for the four unknown clusters based on their similar abundance profiles **(Fig. 5e and Supplementary Fig. 4d)**. We trained a Support Vector Machine (SVM) classifier on the abundance data to define the boundaries of each cellular compartment and applied it to proteins of unknown localization to generate a score that reflects their probability of belonging to each cluster **(Fig. 5f)**. Overall, 4499 of the 6907 proteins (65%) were assigned to one of the zoospore niches, 657 of them to one of the four UZCs.

### Converging lines of evidence reinforce the identification of apical complex compartments

While the UZCs on our spatial proteome present good candidates for components of the apical complex, we sought orthogonal lines of evidence to test this hypothesis. As the apical complex is unique to zoospores, we asked which clusters were enriched in zoospore-specific proteins from our quantitative proteomic data. All four UZCs were highly enriched in proteins exclusive for the zoospores and strongly depleted of proteins common to all cell stages **(Fig. 6a)**. This is consistent with the patterns seen for the clusters representing the flagella, which is also a feature limited to the zoospores. Interestingly, UZC1 & 2 also contained proteins found in the Mixed Sporangium sample, whereas UZC3 & 4 did not. Given that zoospore formation had commenced in this sample, this suggests a developmental order where UZC1 and 2 are earlier forming compartments and UZC3 and 4 form later during zoospore maturation. Zoospore and mixed sporangium-specific proteins of the Golgi / Plasma membrane cluster suggest a specialized role in trafficking proteins to the apical complex organelles and/or specific surface proteins in this stage.

**Figure 6:**
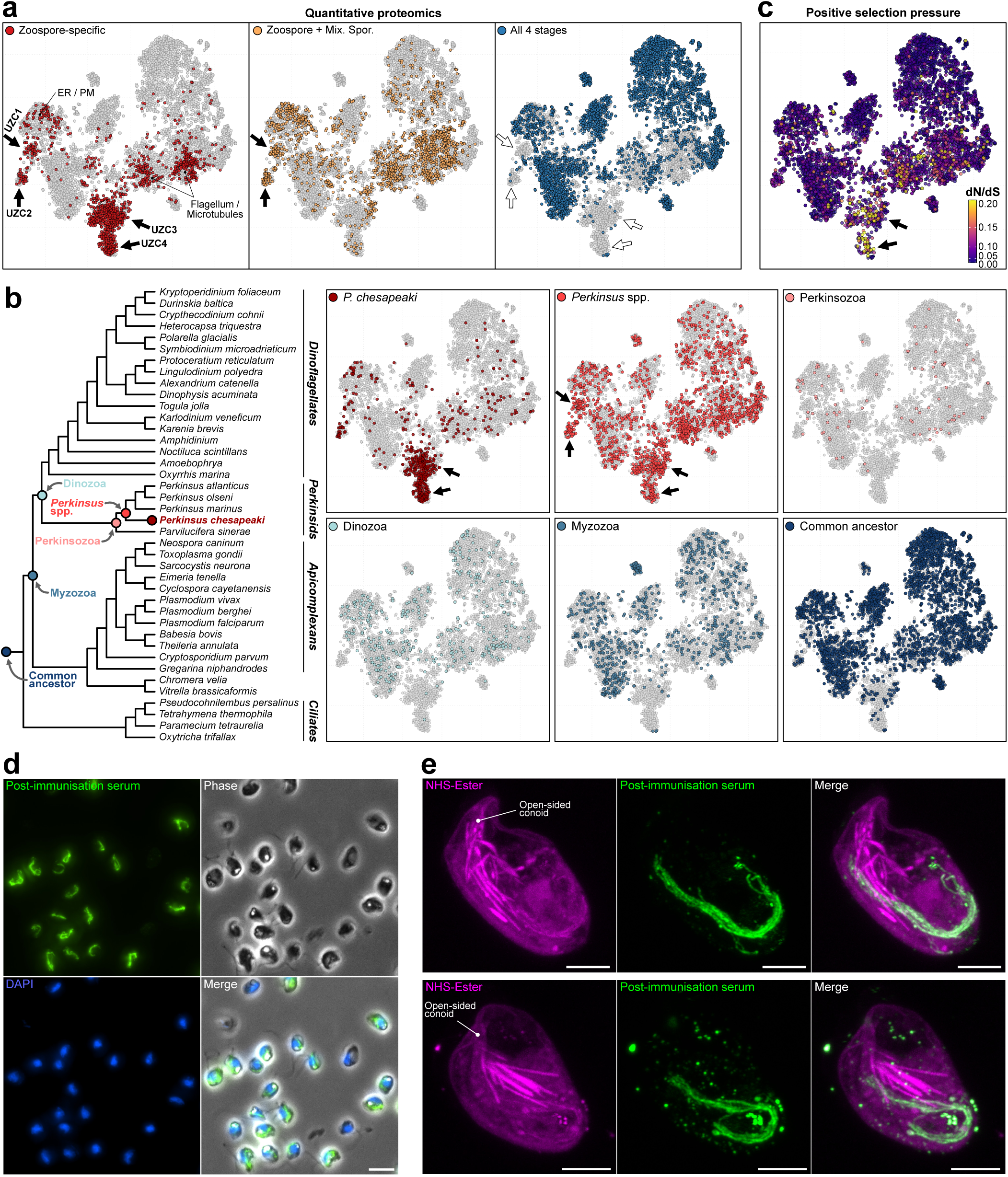
**Orthologous evidence for apical complex compartments in *P. chesapeaki***. **a** - Quantitative proteomics data plotted on the t-SNE projection. “Zoospore-specific” = proteins only detected in the zoospore samples. “Zoospore + mix. spor.” = proteins detected in zoospores and mixed sporangium samples only. “All 4 stages” = proteins detected in all four cell stages. UZCs with apparent enrichment or depletion of proteins are shown by black or white arrows, respectively. **b** - Evolutionary origin of *P. chesapeaki* proteins across the spatial proteome. Left: phylogenetic tree of 40 alveolates where colored nodes mark six ancestral origins of increasing age (*P. chesapeaki*, *Perkinsus* spp., Perkinsozoa, Dinozoa, Myzozoa, Common ancestor) assigned by orthology. Right: t-SNE projection with proteins coloured by evolutionary origin. Black arrows indicate enrichment in the UZCs when relevant. **c** - Non-synonymous to synonymous mutations ratio (dN/dS) plotted on the t-SNE projection. Black arrows indicate UZCs enriched in proteins with high dN/dS ratios. **d** - Indirect immunofluorescence assay on zoospores with post-immunisation serum raised against an astacin specific peptide. Scale bar = 5 µm. **e** - U-ExM on zoospores stained with the anti-astacin serum. Scale bar = 5 µm.

Parasite proteins involved in host specificity and adaptation are frequently encoded by lineage-restricted genes that emerged late in evolution, at or near the point of speciation (Barylyuk *et al*. 2020, Chisholm *et al*. 2026). If the UZCs represent compartments engaged in *Perkinsus* host-parasite interaction, as it is the case for apicomplexan apical complexes, they would be expected to be biased for recently evolved proteins. We therefore determined the node at which each protein first appeared during alveolate evolution and projected these timepoints of evolution onto the t-SNE map **(Fig. 6b)**. Ancient proteins, present in the common ancestor of Alveolata, Myzozoa or Dinozoa, were broadly distributed across generic eukaryotic compartments, as expected. Proteins that emerged with the *Perkinsus* genus, were also broadly distributed, but also were included in all four UZCs. Significantly, UZC3 and UZC4 were mainly populated by proteins that emerged with *P. chesapeaki* speciation, consistent with a potential role in host-specific adaptation.

A further hallmark of proteins involved in host-parasite interactions is evidence of positive selective pressure that manifests as high ratios of non-synonymous to synonymous substitutions (dN/dS) in their coding sequences. This pattern is observed across the major apicomplexan parasites in surface proteins and apical complex compartments relevant to host interaction (Barylyuk *et al*. 2020, Guerin *et al*. 2023, Chisholm *et al*. 2026). We calculated dN/dS ratios of genes present in *P. chesapeaki* and at least one other species of *Perkinsus* and projected these values onto our t-SNE map **(Fig. 6c)**. High dN/dS ratios were enriched in UZC3 and UZC4, and to a lesser extent in the flagellum/microtubule clusters, but not in UZC1 and UZC2. These data further indicate that UZC3 and UZC4 might contain proteins interacting with the host.

Finally, we generated a polyclonal antibody against a UZC protein to test if it would be observed within a compartment of the apical complex by indirect immunofluorescence assay (IFA). We chose one of the astacin metalloproteases (CAMPCHE_112043) that we detected as zoospore-specific, and that belonged to UZC1. The immunogen was a short peptide unique to this astacin, predicted to lie in a flexible loop. By western blot, the post-immune serum showed strong reactivity, although to multiple band sizes that might indicate processed forms and/or post-translational modifications **(Supplementary Fig. 5a)**. By IFA on zoospores, the post-immune serum stained elongated filamentous structures extending from the apical to the basal pole, while the pre-immune serum showed no labelling of zoospores **(Fig. 6d and Supplementary Fig. 5b)**. Using U-ExM, the astacin signal was resolved as a wavy bundle of multiple thin structures emerging near the base of the open-sided conoid and extending toward the basal pole, long enough to curve back around the nucleus **(Fig. 6e)**. The morphology and position of these structures closely match the conoid-associated micronemes described by electron microscopy (Perkins 1976, Blackbourn *et al*. 1998) as well as our cryo-ET data. This suggests that UZC1 likely corresponds to the conoid-associated micronemes, one of *P. chesapeaki* apical complex organelles.

Taken together, the four UZC display expected characteristics of apical complex compartments: stage-specificity, recent evolutionary origin, elevated dN/dS ratios, and the morphology of a UZC1 marker protein.

### Investigating the composition of the predicted apical complex organelles

The SVM predictions provided a formal list of proteins for each UZC and we investigated their overall composition to infer potential functions. First, we searched for orthologues of characterized *Plasmodium* and *Toxoplasma* proteins. Only 10 out of 74 UZC1 proteins, 18 out of 368 UZC3 proteins and 2 out of 149 UZC4 proteins possessed such orthologues **(Supplementary Fig. 6a)**, noting that limited conservation of apical complex proteins has also been observed within Apicomplexan (Barylyuk *et al*. 2020, Guerin *et al*. 2023). Nevertheless, several of these orthologues localise to apical complex compartments in Apicomplexa and are secreted or involved in either the maturation of apical complex proteins or the signalling that triggers their secretion **(Supplementary Fig. 6b)**. UZC1 contained both an orthologue of ARO (Armadillo Repeat Only protein) which is found at the rhoptry surface and mediates their apical positioning (Cabrera *et al*. 2012, Mueller *et al*. 2013), and an orthologue of *Toxoplasma* ASP3 (Aspartyl Protease 3) and *Plasmodium* Plasmepsin IX, that are essential maturases for micronemal and rhoptry proteins (Dogga *et al*. 2017, Nasamu *et al*. 2017). Similarly, UZC3 contained an orthologue of Plasmepsin X, an exoneme protease that processes essential apical complex effectors (Nasamu *et al*. 2017). UZC3 also contained orthologues of DGK1 (Diacylglycerol Kinase 1), which generates the phosphatidic acid required for microneme secretion (Bullen *et al*. 2016), and two orthologues of GRA56, a secreted dense granule α-galactosidase implicated in *Toxoplasma* cyst wall remodelling (Nadipuram *et al*. 2020). Finally, two orthologues of *Plasmodium* apicortin (also known as DCX), a tubulin-binding protein localising in the lumen of the conoid fibres, were found in UZC3 (Orosz 2021, Zeeshan *et al*. 2026, Zeng *et al*. 2026).

Conserved protein domains also provide good indications of function, therefore, we searched the UZC for proteins associated with Pfam and PANTHER functional domains. Here, 19 out of 74 UZC1 proteins, 20 out of 66 UZC2 proteins, 46 out of 368 UZC3 proteins and 10 out of 149 UZC4 proteins possessed such domains **(Fig. 7a)**.

**Figure 7:**
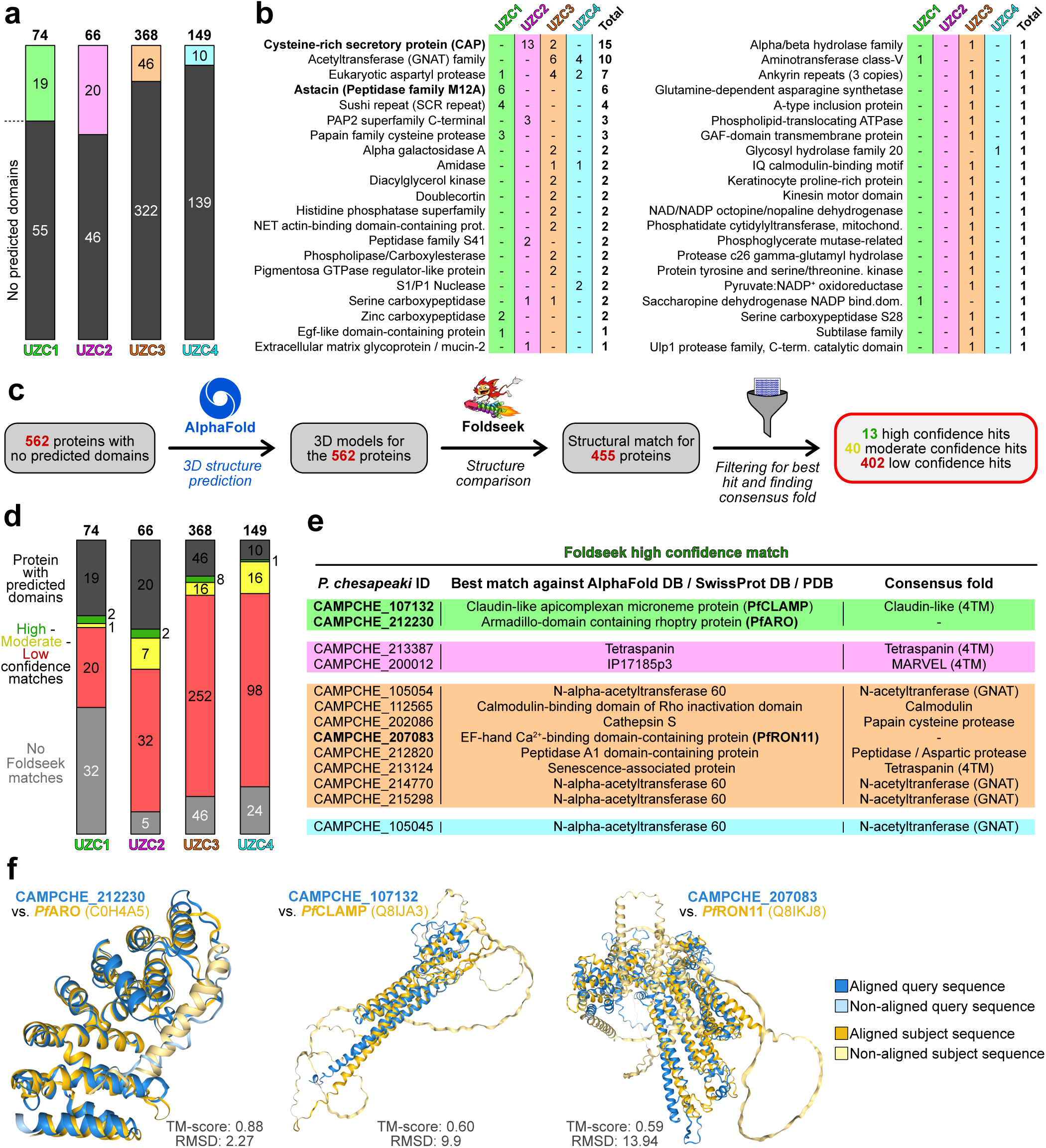
**Composition of the uncharacterized zoospore clusters**. **a** - Number of UZCs proteins with predicted Pfam/PANTHER domains. **b** - Pfam/Panther predicted domains found in the four UZCs. The number of proteins possessing each domain is also indicated. **c** - Pipeline to find structural matches for all UZCs proteins lacking predicted domains using AlphaFold and Foldseek. **d** - Number of proteins with high, moderate, low confidence structural matches. **e** - List of the Foldseek high confidence structural matches. **f** - Alignment of AlphaFold prediction of *Perkinsus chesapeaki* (blue) to their best predicted apicomplexan match found on the AlphaFold database (yellow).

In UZC1 the most common conserved domains were astacins (six proteins), a feature previously noted in the quantitative proteomics **(Fig. 7b)**. A further four proteins contained Sushi repeats (also known as complement control protein (CCP) modules or short consensus repeats (SCR)) **(Fig. 7b and Supplementary Fig. 6c)**, a domain typically found in extracellular proteins mediating host–pathogen interactions and cell–cell adhesion. Sushi repeats are found in apicomplexan apical complex proteins, including *Toxoplasma* RON1 (rhoptry neck protein 1) and its *Plasmodium* orthologue ASP (apical sushi protein), both involved in host cell invasion, as well as *Toxoplasma* RON9 (Bradley *et al*. 2005, O’Keeffe *et al*. 2005, Lamarque *et al*. 2012). In addition, UZC1 contained a protein combining epidermal growth factor-like (EGF-like) and thrombospondin type 1 (TSP1) domains, a combination linked to cell adhesion and found in several secreted or transmembrane apicomplexan microneme proteins (Chen *et al*. 2008, Sheiner *et al*. 2010). UZC1 also contained numerous proteases, namely three papain family cysteine proteases, two zinc carboxypeptidases and one aspartyl protease. UZC2 was largely dominated by 13 of the CAP-domain proteins, previously described from our quantitative proteomics, along with three proteins with PAP2 (phosphatidic acid phosphatase) domains, part of a larger sphingomyelin synthase domain, and, as in UZC1, proteases (two S41 family peptidases and one serine carboxypeptidase). UZC3 possessed the broadest panel of domains: acetyltransferase domains occurred in six proteins; two had CAP-domains; several proteases and degradative enzymes occurred, including α-galactosidases (the GRA56 orthologues described above); and amidase, phospholipase/carboxylesterase and α/β-hydrolase domains. UZC4 contained the fewest domain-bearing proteins, with domains shared with other UZCs, including four acetyltransferases, two aspartyl proteases and one amidase. It also contained S1/P1 nucleases, which seem at odds with the composition of these clusters. Our quantitative proteomics showed them to be expressed across all stages, and therefore might co-fractionate with, rather than belong to, the candidate apical complex compartments.

Given that 562 of the UZC proteins lacked conserved domains, we also sought evidence for potential protein function via structural modelling. We performed a structural search for the remaining 562 proteins lacking predicted domains. Structures were predicted with AlphaFold and compared using Foldseek against databases of predicted (AlphaFold DB, Swiss-Prot) and experimentally determined (Protein Data Bank - PDB) structures, yielding structural matches for 455 proteins **(Fig. 7c)**. For each query, the best-scoring match was assigned a confidence tier based on its query TM-score: high (> 0,5), moderate (0,3 - 0,5) or low (< 0,3). As the best-scoring match was not always representative of all hits, we manually inspected each match list and assigned a consensus fold or family name where possible.

High-confidence structural matches were obtained in 13 UZC proteins **(Fig. 7d-e)**, three of which matched apicomplexan proteins of, or related to, the apical complex **(Fig. 7e-f)**. The ARO orthologue was again recovered as a clear structural match to its apicomplexan counterparts. A strong structural match was also found for *Plasmodium* rhoptry protein RON11, which plays an important role in rhoptry biogenesis (Anaguano *et al*. 2024, Liffner *et al*. 2026). A structural match for CLAMP, a claudin-like microneme protein involved in rhoptry discharge and invasion, was also found (Loubens *et al*. 2023, Valleau *et al*. 2023). Among high- and moderate-confidence matches, several other protein types were conspicuous. Consistent with the domain search, N-acetyltransferase-like proteins were abundant, especially in UZC3, along with several protease types, including papain-like cysteine and aspartic proteases **(Fig. 7e and Supplementary Fig. 6d)**. Proteins with four transmembrane domains, such as tetraspanins and other 4TM families, were highly represented, especially in UZC1 and UZC2, and lipocalin-like proteins, small secreted carriers of hydrophobic molecules, were common in UZC3 and UZC4.

## DISCUSSION

Since their first ultrastructural descriptions, the apical structures of *Perkinsus* zoospores have been named and interpreted by analogy with the apical complex found in apicomplexans (Perkins 1976, Perkins 1996). These assignments, however, lacked any direct knowledge of the molecular composition of these structures that could indicate orthologous proteins or conserved functions and behaviours supporting a true homology. The apicomplexan apical complex is well characterized, both for the molecular effectors of parasitism it contains and, more recently, for its structure, thanks to the superior preservation and resolution of cryo-ET (Theveny *et al*. 2022). Together, this knowledge provided a framework to compare these structures with those of *Perkinsus*, a non-apicomplexan parasite.

Using a combination of developmental differential proteomics, subcellular spatial proteomics, as well as comparative genomics from related Alveolata, we have identified 657 proteins potentially implicated in the *P. chesapeaki* apical complex. These proteins are mostly specific to the zoospore stage and resolved into four distinct subcellular niches (UZC1–4), each of which are dominated by signal-peptide-containing proteins consistent with secretory structures. Furthermore, the UZCs are enriched for evolutionarily recent proteins and proteins under positive selection which are both characteristics of rhoptry, microneme and dense granule proteins in apicomplexan parasites (Barylyuk *et al*. 2020, Guerin *et al*. 2023, Attree *et al*. 2026, Chisholm *et al*. 2026). We verified one of these compartments (UZC1) as one of the membrane-bound organelles whose position and morphology is consistent with the conoid-associated micronemes. The UZCs contained both protein orthologues, as well as proteins with conserved domains or structures consistent with the functions of the apical complex in Apicomplexa.

Across apicomplexan diversity the secreted cargo of the apical complex is fast evolving and usually lineage-specific, reflecting the diversity of host and cell types infected (Anantharaman *et al*. 2007, Reid 2015). However, the molecular machinery that builds these organelles, prepares their cargo, and manages secretion show greater conservation, and several of these conserved features are evident in *Perkinsus* zoospore UZCs. For example, ARO and RON11 have structural roles in apicomplexan rhoptries, for their apical positioning and their biogenesis, respectively (Beck *et al*. 2013, Mueller *et al*. 2013, Anaguano *et al*. 2024, Liffner *et al*. 2026). Further, apicomplexan host-interacting effectors are processed for their maturation by ASP3 in *Toxoplasma* and plasmepsins IX and X in *Plasmodium*, which are essential for invasion and egress (Dogga *et al*. 2017, Nasamu *et al*. 2017, Pino *et al*. 2017). Orthologues of these proteases in the UZCs suggest that *Perkinsus* effectors might undergo similar proteolytic maturation. Furthermore, the large number of N-acetyltransferases echoes the widespread N-terminal acetylation of secreted proteins in apicomplexans (Nyonda *et al*. 2022).

Our ultrastructural analysis also suggests deep conservation of the machinery used for controlled secretion through the apical complex. We identified an apical vesicle (AV) within close proximity to the plasma membrane at the apex of *Perkinsus*. This feature was previously thought to be restricted to the Apicomplexa. In apicomplexans the AV serves as the docking site for rhoptries before their content is discharged into the host cell (Aquilini *et al*. 2021). Its presence in *Perkinsus* would therefore suggests that at least some of the apical organelles are secretory in nature and indicates that this feature was present in ancestors of myzozoans.. Some apicomplexans also show a conspicuous ordering of vesicles within the conoid lumen. In *T. gondii* a row of microtubule-associated vesicles (MVs) is believed to serve as a ‘conveyer belt’ of incoming AVs to enable sequential release of its multiple rhoptries (Dos Santos Pacheco *et al*. 2024). In *Perkinsus*, the ordered array of conoid-associated micronemes is suggestive of a similar sequential programme of secretion. While it is unknown if there is a homology basis to this similarity, it suggests a common function of the conoid in organising secretory compartments in both lineages.

The conservation of orthologous processes of building, activating and managing the apical complex, as well as the wide similarity of cargo proteins containing domains implicated in host interactions provides a strong case for the *Perkinsus* apical complex being homologous to that of Apicomplexa. In turn, this reinforces the conclusion that this structure occurred in the myzozoan common ancestor, and highlights conserved ancestral processes. The comparison with *Perkinsus* also illuminates differences that might be indicative of how this cell feature evolved and continues to evolve.

The conoid of well-studied apicomplexans is built from tubulin fibres with a comma-shaped profile (Hu *et al*. 2002). This adaptation from canonical microtubules is believed to have enabled these fibres to adopt a shallow angle with respect to the conoid’s circular profile and bend with its narrow circumference. While previous TEM data have indicated that perkinsozoan open-sided conoids are built from closed microtubules (Perkins 1976, Garcés and Hoppenrath 2010, Lepelletier *et al*. 2014, Rene *et al*. 2021), our tomograms show that in *Perkinsus* they possess a unique flattened cross-section. We observe that published micrographs suggest a similar cross-section in another perkinsozoan, *Maranthos nigrum* (Rene *et al*. 2021), and in *Colpodella vorax*, a free-living close relative of apicomplexans (Brugerolle 2002). We also note that recent cryo-ET of forming *Toxoplasma* daughter cells suggests that conoid microtubules pass through a similarly flattened state during their formation, before opening into the mature fibre (Li *et al*. 2023). This flattened shape thus appears intermediate between the circular cross-section of canonical microtubules and the open, comma-shaped conoid fibres of apicomplexans (Hu *et al*. 2002), and might indicate an ancestral adaptation for microtubule bending. In *Toxoplasma*, apicortin (DCX) has been implicated in the comma shape of conoid fibres and in overall conoid stability (Nagayasu *et al*. 2017, Leung *et al*. 2020, Orosz 2021). The presence of apicortin orthologues in *Perkinsus* UZC3 likewise points to a role in the open-sided conoid, although whether they contribute to the flattened arrangement of its microtubules remains to be tested. Apicortin is unlikely to act alone, as the comma shape of apicomplexan conoid fibres probably results from several proteins that progressively deform the microtubules as they assemble (Zeng *et al*. 2026), and the luminal densities we observe in these conoid microtubules could comprise multiple of such proteins.

Our cryo-ET data add a further structural dimension to this evolutionary picture of the conoid. The tomograms revealed the presence of a structure similar to preconoidal rings at the zoospore apex. In apicomplexans, these rings serve as the platform for assembling the gliding motility machinery used for dissemination and invasion (Dos Santos Pacheco *et al*. 2022, Martinez *et al*. 2023). *Perkinsus* zoospores, however, swim with flagella rather than glide, and their role in *Perkinsus* remains to be determined. Nevertheless, their presence in *Perkinsus* indicates that preconoidal rings predate apicomplexans and suggests that their role in gliding motility was an innovation layered onto an older, as yet unidentified function.

Apicomplexan secretory compartments are often distinguished by their appearance in electron microscopy: rhoptries by their characteristic club shape, micronemes by their smaller size and greater number, and dense granules by their electron opacity. But for many taxa the presumptions of role and function often lack any basis of molecular composition or secretory behaviour. In *Cryptosporidium*, structures previously identified as dense granules by ultrastructure were recently shown by spatial proteomics to include a further secretory organelle, the small granules, with a distinct protein composition (Guerin *et al*. 2023). Furthermore, micronemes at the apex of *Plasmodium* ookinete can adopt thin apical necks with resemblance to small rhoptries, further confounding the link between appearance and identity (Koreny *et al*. 2021). In the ultrastructural literature for *Perkinsus* species, variable numbers of apical organelles have been named, without knowledge of their composition or behaviour (Perkins 1976, Azevedo 1989, Perkins 1996, Blackbourn *et al*. 1998, McLaughlin *et al*. 2000, Coss *et al*. 2001). Our spatial proteomic data resolve four distinct subcellular niches associated with the apical complex, which could correspond either to cryptic compartment types, as in *Cryptosporidium* (Guérin et al. 2023), or to sub-compartments of the same organelle, as seen for rhoptry proteins in *Toxoplasma*, which resolved into two separate clusters (Barylyuk *et al*. 2020). Nevertheless, UZC proteins bearing membrane anchors and host-interaction domains suggest microneme-like surface functions, whereas the putative apical vesicle points to direct, rhoptry-like secretion into the host. *Perkinsus* may therefore offer a tractable system for exploring how secretory organelles adopt diverse morphologies, a question equally relevant to apicomplexans.

Our new data for the *Perkinsus* zoospore and the proteomes of the UZCs, also provides new insights into the general biology of this otherwise poorly understood cell stage. What is known of *Perkinsus* infection, and of the early interactions with its host, comes almost exclusively from vegetative stages and their encounters with host haemocytes (Soudant *et al*. 2013). The parasite’s secreted products, regarded as key virulence factors, have likewise been characterised only in these stages, and are dominated by serine proteases that degrade host tissue and suppress haemocyte defences (La Peyre and Faisal 1995, Garreis *et al*. 1996). Since most *Perkinsus* hosts are filter feeders, non-motile vegetative cells released from infected individuals can be taken up directly from the water column, making passive ingestion an important route of infection. Yet, the elaborate apical complex of the motile zoospore suggests an important role in infection for this stage too, but how it interacts with host tissues remains largely unexplored. The UZC proteins are predominantly zoospore-specific and therefore present a potential independent secretome that zoospores may deploy at the onset of infection. Amongst these, adhesins (TSP1-EGF and sushi-domain proteins) might mediate attachment to the gill and palp epithelium while secreted proteases such as the UZC1 astacins, might have a role in damaging host tissues. Other UZCs might be involved in sporangium maturation and zoospore release. In apicomplexans, egress is driven by regulated secretion of effectors, such as the perforin-like protein PLP1 from *Toxoplasma* micronemes and the protease SUB1 from *Plasmodium* exonemes (Yeoh *et al*. 2007, Kafsack *et al*. 2009). By analogy, the abundant UZC proteases are plausible candidates for breaking down the discharge plug (Perkins 1996, Sunila *et al*. 2001). Beyond the apical complex, this study provides the first subcellular atlas of a perkinsid, giving cellular context to nearly 7000 proteins, paired with quantitative proteomics tracking their expression across life stages. Collectively, the data provide a wide resource dissecting the *Perkinsus* infection process at the molecular level.

Taken together, our data suggest that the machinery for building, loading and discharging the apical organelles predates the rise of apicomplexan parasites. The apical complex is, thus, not a signature of Apicomplexa only. Parasitism has evolved multiple times independently in Myzozoa, and throughout both major lineages of this group the apical complex has also been implicated in feeding, which is presumed to be its ancestral function. Ongoing studies and understanding of this fascinating structure, therefore, must be informed by both its antiquity and adaptability to lifestyle and host context. In *Perkinsus*, the molecular and ultrastructural complexity of its apical complex indicates that the zoospore likely plays a far richer role in the parasite’s life cycle than its brief, free-swimming existence suggests.

## ACKNOWLEDGEMENTS

We thank Yong-In Kim and the Cambridge Centre for Proteomics (CCP) for the processing and analysis of protein samples. We thank the ISMB EM facility where EM grids were prepared and screened. FIB-milling and data collection was performed at eBIC. We acknowledge Diamond Light Source for access and support of the cryo-EM facilities at the UK national Electron Bio-imaging Centre (eBIC) proposal Bl34130. We also thank Christopher Dungan (Cooperative Oxford Laboratory, Maryland, USA) and Ferenc Orosz (Institute of Molecular Life Sciences, Budapest, Hungary) for useful discussions. N.D.S.P was supported by a Swiss National Science Foundation Postdoc.Mobility fellowship (Grant number 217798). S.A.C was supported by Wellcome Trust Investigator Award to R.F.W (Grant number 214298/Z/18/Z). N.D.S.P, V.F and R.F.W were supported by the Gordon and Betty Moore Foundation to R.F.W (Grant number GBMF9194, https://doi.org/10.37807/GBMF9194). A.B is funded by a UCL Research Excellence Scholarship. J.L.F is funded by Wellcome Career Development award (Grant number 227774/Z/23/Z).

## AUTHORS CONTRIBUTIONS

N.D.S.P and R.F.W conceived the study. N.D.S.P performed all cell culture related experiments, U-ExM, immunofluorescence and western blotting. A.B and J.L.F performed the cryo-ET and related analysis. N.D.S.P performed the comparative proteomics experiment. N.D.S.P and S.C performed the comparative proteomics analysis with V.F support. N.D.S.P and S.A.C performed the spatial proteomics experiments. S.A.C performed the analysis of the spatial proteomics experiments with support from V.F. V.F performed *Perkinsus* computational analyses (protein features, evolutionary origin, dN/dS, conservation across species) and performed the AlphaFold-Foldseek analysis, interpreted by N.D.S.P. N.D.S.P wrote the original manuscript. N.D.S.P and R.F.W reviewed and edited the manuscript to its final form. All authors read and approved the final version.

## DATA AVAILABILITY

The mass spectrometry proteomics data have been deposited to the ProteomeXchange Consortium via the PRIDE partner repository (Perez-Riverol *et al*. 2025) with the dataset identifier PXD086177. All relevant raw data are available in Source Data Table.

## ADDITIONAL DATA

**Source Data Table**: Table containing all the raw numerical data, uncropped western blot images, and full datasets presented in this study.

**Supplementary Movie 1**: U-ExM z-stack through *P. chesapeaki* zoospore presented in Fig. 3a.

**Supplementary Movie 2**: U-ExM z-stack through *P. chesapeaki* zoospore presented in Fig. 3b.

**Supplementary Movie 3**: Cryo-ET tomogram movie for Fig. 3D and Supplementary Fig. 3d.

**Supplementary Movie 4**: Cryo-ET tomogram movie for Fig. 3E and Supplementary Fig. 3e.

## MATERIALS AND METHODS

### Perkinsus chesapeaki cell culture

*Perkinsus chesapeaki* (ATCC strain PRA-66) was grown at 25 °C in ATCC medium 1886 (also called Perkinsus Broth Medium - PBM). For maintenance, cells were typically subcultured every other week by transfer of 200 µl of culture in 10 ml of medium in a T-25 culture flask.

### Media preparation

PBM was prepared according to the ATCC medium 1886 formulation. Ingredients were combined and the pH measured; when necessary, it was adjusted to 7.0–7.2. The medium was filter-sterilized through a 0.22 µm PES Stericup unit (Merck Millipore).

LpcYM was prepared as described by Maeda and colleagues (Maeda *et al*. 2021). All ingredients except the lipid concentrate were combined and filter-sterilized (0.22 µm PES Stericup - Merck Millipore). Lipid concentrate (Lipid Mixture 1000x - L5146 - Sigma-Aldrich) was added immediately before use at a final concentration needed (v/v).

Filtered artificial seawater (FASW) was prepared by dissolving Red Sea Salt (Red Sea) in water to a salinity of 30 g/L, followed by filter sterilization (0.22 µm PES Stericup - Merck Millipore). Where indicated, lipid concentrate was added when needed to 2 % (v/v) (Maeda *et al*. 2022).

All media were stored at 4 °C and warmed to room temperature before use.

### Zoosporulation optimization

LpcYM with different lipid concentration (0-2-4% - v/v) was prepared. 300µl of stationary-phase culture (roughly 2×10^6^ cells) was added to 10mL of lipid supplemented LpcYM in a T-25 culture flask. After 48h of incubation at 25°C, pictures of cultures were taken for reference. Then, 2mL of those hypnospore were gently centrifuged (500 x g for 5min), the medium was discarded and the pellet were resuspended in 10mL of either PBM or FASW-2LC and put in a T-25 culture flask before being incubated for 7 days at 25°C. Cultures were imaged using a Leica DM IL inverted microscope using a Leica 20x/0.30 objective and an HC PLAN 10X /20 eye lense. Three fields of view per flasks were taken and the amount of each cell stage was quantified from those images. “Unknown” stands for cells that can’t be assigned to any other groups based on morphology. Three independent replicates were performed. All raw numerical data are available in Source Data Table.

### Zoosporulation time-course

300µl of stationary-phase culture (roughly 2×10^6^ cells) was added to 10mL of LpcYM (2% lipid mixture v/v) in a T-25 culture flask. After 48h of incubation at 25°C, 2mL of those hypnospore were gently centrifuged (500 x g for 5min), the medium was discarded and the pellet were resuspended in 10mL of PBM and put in a T-25 culture flask. Those cultures were incubated at 25°C and pictures were taken every day for 7 days. Cultures were imaged using a Leica DM IL inverted microscope using a Leica 20x/0.30 objective and an HC PLAN 10X /20 eye lense. Three fields of view per flasks were taken and the amount of each cell stage was quantified from those images. Three independent replicates were performed.

### Cell size measurement

Images of purified zoospores, hypnospores and vegetative stages were taken and cell size were measured using ImageJ software (version 1.54f). Images for hypnospore and vegetative stages were acquired using a Leica DM IL inverted microscope using a Leica 40x/0.50 objective and an HC PLAN 10X /20 eye lense. Purified zoospores were placed in a 4 Well µ-Slide (Ibidi) and images were acquired using a Nikon Eclipse Ti2 widefield microscope with a Nikon objective lens (Plan APO, 100x/1.45 oil) with a Hamamatsu C11440, ORCA Flash 4.0 camera. Three independent replicates were performed.

### Zoosporulation efficiency restauration

A *P. chesapeaki* culture maintained by weekly passage in PBM for two years showed a zoosporulation efficiency of 10% under the optimized protocol described above. To re-generate a more zoosporulation-competent cell line, zoospores from this culture were purified, resuspended in PBM, and maintained for 2–3 weeks without medium exchange to allow conversion to vegetative stages. The resulting culture was passaged once under standard maintenance conditions, after which zoosporulation efficiency was assessed at day 7 as described above, in parallel with the parent culture. Three independent biological replicates were performed.

### Ultrastructure expansion microscopy

Expansion microscopy was performed as described previously with few modifications (Dos Santos Pacheco and Soldati-Favre 2021, Gambarotto *et al*. 2021). In short, purified zoospores were fixed in suspension using 4% paraformaldehyde – 0.1% Glutaraldehyde in sorbitol 10% (v/v) for 10min. The suspension of fixed zoospores was then placed on top of poly-D-lysine (Gibco) coated coverslips and centrifuged at 500 x g for 3min. The coverslips were incubated for 3-5 hours at 37 °C in a mix of 1.4% formaldehyde/2% acrylamide diluted in PBS. The coverslips were then used to cover drops of monomer solution (19% sodium acrylate/10% acrylamide/0.1% bis-acrylamide) supplemented with 0.5% ammonium persulfate (APS) and 0.5% tetramethylethylenediamine (TEMED) to initiate the gel polymerization. After an incubation of 30 min at 37 °C, the fully polymerized gels were detached from the coverslip and incubated for 1 h 30 min at 95 °C in denaturation buffer (200 mM SDS, 200 mM NaCl, 50 mM Tris in water, pH 9). Gels were then expanded in MilliQ water for at least 45 minutes in total with one or two water changes.

For staining, gels were shrunk in PBS for 20 minutes, cut, and incubated for 3 h with agitation in the appropriate primary antibodies diluted in freshly prepared 2% BSA-PBS. Antibodies against acetylated-tubulin (Sigma Aldrich - MABT868) was used at 1:1000 dilution and the anti-astacin serums were used at 1:1000 dilutions. After three 10-min washes in PBS, gels were incubated for 2 h with agitation and in the dark, in the appropriate fluorescent secondary antibodies (dilution 1:1500). Following three further 10-min washes in PBS, gels were expanded in water for at least 1 h. Gels were stained with Alexa Fluor™ 594 NHS Ester (ThermoFisher Scientific) diluted in PBS (1:500) for 1 hour before three final washes in PBS.

Images were acquired using a Leica SP8 confocal microscope (operated with its Leica LAS X interface) with a 63x lens (1.4 oil) and a combination of two PMT fluorescence detectors and one hybrid GaAsP detector (HyD). All fluorescence images were processed using Fiji software.

### Cryo-ET – Plunge freezing

3µl of purified zoospores in suspension were applied onto a freshly plasma-cleaned UltrAuFoil R1.2/1.3 300 mesh EM grid (Quantifoil) in the Leica GP2 chamber (25°C and 85% humidity). Grids were back-blotted for 15 seconds before plunge-freezing into liquid ethane cooled by liquid nitrogen. Grids were stored under liquid nitrogen until imaging.

### Cryo-ET – Cryo-FIB milling

Clipped grids were loaded into an Aquilos2 cryo-FIB/SEM dual-beam microscope (ThermoFisher Scientific). Overview SEM tile set images of the grids were collected using Maps software (ThermoFisher Scientific). The grids were sputter coated with a thin layer of platinum, then an organometallic platinum layer was deposited onto the sample using a GIS (gas-injection-system). Lamella sites were targeted based on sample thickness and ice quality in Maps and these were imported into AutoTem 2.4 (ThermoFisher Scientific), where eucentric height was automatically calculated. Lamella were milled at a target angle at 12° between the EM grid and the gallium ion until under 300nm in a stepwise series of decreasing currents. Polishing of all lamella was done at the end of the session to give a target thickness of ∼150nm. Grids were stored in liquid nitrogen for a maximum of 3 weeks before imaging in the TEM.

### Cryo-ET – Data collection

FIB-milled grids were rotated 90° and loaded into a Titan Krios microscope (ThermoFisher Scientific) equipped with a K3 direct electron detector and (Bio-) Quantam energy filter (Gatan). Tomographic data was collected with Tomo5 (ThermoFisher Scientific) with the energy-selecting slit set to 20eV. Datasets were collected using the dose-symmetric acquisition scheme at ±60° tilt range with 3° tilt increments at a nominal magnification of 42,000x (pixel size 2.14Å). For all datasets, 6-8 frames were collected between 2.5 and 6µm defocus, and the total fluence was kept to less than 120e^-^/Å^2^.

### Cryo-ET – Tomogram reconstruction and segmentation

Motion-correction and CTF-estimation were performed in Warp (https://warpem.github.io/warp/). Tilt series were initially aligned using the WarpTools wrapper for IMOD’s etomo patch tracking (Mastronarde and Held 2017). Bad tilts were then excluded, and alignment was refined using MissAlignment (Chaillet *et al*. 2026). CTF-corrected tomograms were subsequently reconstructed at a pixel size of 8.52Å.To improve contrast, tomograms were denoised using either cryoCARE (Buchholz *et al*. 2019) or Isonet2 (Liu *et al*. 2025). Denoised tomograms were used for visualisation and segmentation.

Membranes were segmented automatically using MemBrain-v2 (https://github.com/CellArchLab/MemBrain-v2). The resulting segmentations were separated into individual components in napari (Sofroniew *et al*. 2026), using PickMe (https://github.com/janti001/PickMe). Any structures not captured by MemBrain-v2 were segmented manually in IMOD (Kremer *et al*. 1996). Segmentations were visualised in ChimeraX (Pettersen *et al*. 2021). For microtubules, two low resolution sub-tomogram averages (SPMT and conoid) were calculated using PEET (Heumann *et al*. 2011) and backplotted into the tomograms using scripts based on TEMPy (Farabella *et al*. 2015). Segmentations were visualised in ChimeraX (Pettersen *et al*. 2021).

### Quantitative proteomics – Sample preparation

All cultures were inoculated from the same stationary-phase master culture. Within each stage, replicate cultures were set up in parallel on the same day.

*For vegetative stages*: a stationary-phase culture (roughly 1,5×10⁷ cells) was inoculated into 8 mL of PBM. After 96 hours, the culture was syringed with a 27G needle to disrupt clumps, followed by sieving through 40 µm and 20 µm strainers (pluriStrainer®) to remove hypnospores. Cells were pelleted at 1000×g for 10 min, washed with 30 ppt FASW, centrifuged at 2000×g for 10 min, and flash-frozen in liquid nitrogen before storage at −80°C.

*For hypnospores*: a stationary-phase culture (roughly 4×10⁶ cells) was inoculated into 10 mL of LpcYM supplemented with 2% (v/v) lipid mixture (Sigma-Aldrich, L5146). After 48 hours, the culture was pelleted at 500×g for 10 min, washed with 30 ppt FASW, centrifuged at 1000×g for 10 min, and flash-frozen for storage at −80°C. *For mixed sporangia*: a stationary-phase culture (roughly 4×10⁶ cells) was inoculated into 10 mL of LpcYM with 2% (v/v) lipid mixture. After 48 hours, the hypnospores were pelleted at 500×g for 10 min, resuspended in 10 mL of PBM, and transferred to a new flask. After ∼72 hours, cultures containing a mix of hypnospores, early sporangia (2–16 cells), and occasional mature sporangia were pelleted at 500×g for 10 min, washed with 30 ppt FASW, centrifuged at 1000×g for 10 min, and flash-frozen at −80°C.

*For zoospores*: a stationary-phase culture (roughly 4×10⁶ cells) was inoculated into 10 mL of LpcYM with 2% (v/v) lipid mixture. After 48 hours, hypnospores were pelleted at 500×g for 10 min, resuspended in 40 mL of PBM, and divided into four T-25 flasks with 10 mL PBM each. After 96 hours, sporangia containing motile zoospores were disrupted using a 32G needle, allowing zoospore release overnight. The following day, cultures were sieved through 40 µm, 20 µm, and 5 µm strainers (pluriStrainer®) to isolate zoospores. Cells were pelleted at 2000×g for 10 min, washed with 30 ppt FASW, centrifuged again at 2000×g for 10 min, and flash-frozen at −80°C.

For each stage, six replicate samples were originally prepared. After peptide quantification and before mass spectrometry, the sample with the lowest yield in each stage was excluded, leaving five biological replicates per stage for analysis. All 20 samples were processed in a single batch.

### Quantitative proteomics – Sample processing

Parasites pellets were thawed on ice, resuspended in a solution of 8M urea / 100mM triethylammonium bicarbonate (TEAB), and cells were lysed by sonication in a chilled bath (3 cycles of 5 pulses 30 s ON, 30 s OFF at high power, Bioruptor Plus ultrasonic disintegrator, Diagenode). Cell lysates were centrifuged at 13000 x g for 10min in a pre-chilled centrifuged and the clear lysate was transferred into a clean tube while the insoluble material was discarded. Protein concentration in the clear lysate was measured by Pierce™ BCA assay (ThermoFisher).

Proteins were reduced with 10 mM dithiothreitol (DTT) for 1 h at 56 °C and alkylated with 25 mM iodoacetamide (IAA) for 30 min in the dark at room temperature. Proteins were then digested with Trypsin/Lys-C mix (Promega) at a 1:25 enzyme-to-protein ratio for 4 h at 37 °C, diluted eightfold with 100 mM TEAB, supplemented with 0.8µg of enzyme and incubated overnight at 37 °C to complete the digestion.

Peptide were acidified by addition of trifluoroacetic acid (TFA) 1% (v/v) prior desalting using Pierce™ peptide desalting spin columns (ThermoFisher) following the manufacturer’s guidelines. Peptides were eluted in 50% (v/v) acetonitrile, 0.1% (v/v) TFA. Peptide concentration was finally assessed using Pierce™ Quantitative Colorimetric Peptide Assay (ThermoFisher). Peptides were dried by vacuum centrifugation for shipping to the mass spectrometry facility.

### Quantitative proteomics – Data analysis

Raw timsTOF DIA data (20 runs) were processed with DIA-NN v2.0 (Demichev *et al*. 2020) in library-free mode. An in silico spectral library was predicted with DIA-NN’s deep-learning predictor from a FASTA digest of the *P. chesapeaki* predicted proteome combined with the cRAP contaminant database. Contaminant peptides were excluded from normalisation and from the quantification of protein groups that did not contain contaminant proteins. The *in silico* digest used trypsin cleavage after K and R, including before P, and allowed up to one missed cleavage. Peptides of 7–30 residues, precursor charges 2–4, precursor m/z 300–1200 and fragment m/z 100–1700 were considered. Carbamidomethylation of cysteine was set as a fixed modification. Methionine oxidation and protein N-terminal acetylation were allowed as variable modifications, with a maximum of one per peptide, and N-terminal methionine excision was enabled. Peptidoform scoring was enabled. MS1 and MS2 mass accuracies were both fixed at 11 ppm, and the scan window was set to 12. Match-between-runs was enabled, so the data were reanalysed with an empirical spectral library generated from the first pass. Precursors and protein groups were filtered at 1% FDR.

Protein-group quantifications from the mass spectrometry output were analysed in R (v4.6.0) within the QFeatures framework (Gatto and Vanderaa 2026). Protein groups mapping to more than one protein identifier were discarded, retaining only unambiguously assigned groups, and common laboratory contaminants (cRAP) were removed. Protein abundances were log2-transformed and normalised by median centring, whereby the per-sample median was subtracted from each value to correct for differences in total protein loading between runs. Abundance distributions before and after normalisation were inspected using density and box plots to confirm alignment of sample medians.

Stage-level expression was assessed on a detection basis. A protein was considered present in a given stage when it was quantified in at least three of the five replicates of that stage, and absent when quantified in two or fewer. Proteins were classified as stage-specific when they met the detection criterion in exactly one stage and failed it in the remaining three. Pairwise and higher-order overlaps in detection across the four stages were computed as mutually exclusive intersections and visualised as an UpSet plot (UpSetR) (Conway *et al*. 2017). The protein complements of each intersection were exported for downstream annotation. All relevant source data are available in Source Data Table. Claude Opus 5.5 (Anthropic) was used to generate and edit code.

### Quantitative proteomics – Differential expression

Differential abundance was assessed with limma (Ritchie *et al*. 2015) on the median-centred log_2_ abundances, without imputation of missing values. For each comparison, testing was restricted to proteins detected (≥3 of 5 replicates) in both stages being compared; proteins present on only one side of a comparison were instead recorded as comparison-specific on a presence/absence basis. A no-intercept design matrix was fitted per protein (lmFit), the contrast of interest extracted (contrasts.fit), and moderated t-statistics computed by empirical Bayes variance shrinkage (eBayes). P values were adjusted for multiple testing by the Benjamini–Hochberg procedure, and proteins with an adjusted p value ≤ 0.001 and an absolute log_2_ fold change greater than 2 were considered differentially abundant. Each comparison was visualised as a volcano plot of log_2_ fold change against −log_10_ adjusted p value.

### Quantitative proteomics – GO Term enrichment analysis

Functional enrichment was performed on per-stage query sets assembled from the differential-abundance results. For each stage, the query set combined the stage-specific (core) proteins, the proteins detected specifically on that side of the relevant pairwise comparison, and the proteins significantly up-regulated in that stage. The background comprised the full set of contaminant-filtered proteins detected in at least one stage.

Gene Ontology enrichment was carried out with topGO (Alexa *et al*. 2006) using a custom protein-to-GO mapping derived from the InterProScan annotation of the predicted proteome. For each query set, the biological process and molecular function ontologies were tested independently using the weight01 algorithm with Fisher’s exact test, which accounts for the topology of the GO graph, excluding terms annotated to fewer than five proteins (nodeSize = 5). P values were adjusted by the Benjamini–Hochberg method and terms with an adjusted p value ≤ 0.01 were considered significantly enriched. Enriched biological-process and molecular-function terms were visualised as dot plots (ggplot2), with each term positioned by gene ratio, i.e. the number of query proteins annotated to the term divided by the total number of annotated proteins for that term, and sized by its query-protein count.

### Quantitative proteomics – Pfam domain enrichment analysis

The same per-stage query sets and background used for the GO analysis was used. Over-representation of individual domains was evaluated with HyPE v.0.0.2 (Hypergeometric Protein-domain Enrichment - DOI: 10.5281/zenodo.24777202), which compares the number of occurrences of each domain in the query set with its number of occurrences in the background proteome using a hypergeometric test. Multiple test correction was conducted using Benjamini–Hochberg adjusted p-value for enrichment. Domains with an adjusted p-value < 0.05 were considered significantly enriched. Significantly over-represented domains were displayed as dot plots (ggplot2), each domain positioned by the ratio of its query-set occurrence count to its background occurrence count and sized by its query-set count. Terms related to the same type of proteins were manually curated and only the most abundant domain data was presented. Those manually curated terms are italisized and the Pfam ID indicated as “collapsed”.

### Spatial proteomics – Sample preparation

The protocol used for sample preparation was described in previous studies (Barylyuk *et al*. 2020, Chisholm *et al*. 2026) with few modifications:

For experiment 1: approximately 7×10^8^ zoospores were harvested and purified as described previously, centrifuged at 2000 x g for 10 minutes and resuspended in 5 mL of lysis buffer (LB: 12.25% (v/v) sorbitol, 1 mM EGTA, 10mM HEPES) supplemented with EDTA-free protease inhibitors (cOmplete™ EDTA-free Proteinase inhibitor cocktail, Roche). The cells were mechanically lysed by nitrogen cavitation (Simpson et al. 2010) using a Parr Instruments cell disruption vessel model 4639 (45 ml volume) at 1500 psi. The pressurised cell suspension was equilibrated on ice for 20 min, then released through the outlet valve at a rate of ∼2 drops per second. Rate of cell lysis was assessed by counting intact cells in a haemocytometer. Compared to the input, less than 5% of cells were still intact. To reduce viscosity, the cell homogenate was treated with 500U Benzonase nuclease (Millipore, 71205) for 20 min at room temperature, followed by an additional 10 min on ice. The reaction was stopped by addition of 2 mM EDTA.

For experiment 2: the same protocol than for experiment 1 was followed with minimal modifications. Here, 8.6×10^8^ purified zoospores were used. The cells were resuspended in 5 mL of lysis buffer with slight composition change (12.25% (v/v) sorbitol, 1 mM EGTA, 10mM HEPES, 25 mM KCl, 5mM MgCl_2_) and supplemented with EDTA-free protease. After the first round of nitrogen cavitation, 18% of the cells were still intact and a second round of nitrogen cavitation at 1500 psi was performed by pelleting the intact cells at 2000 x g for 10 minutes, reserving the supernatant and resuspending the pellet in 5mL of LB. After the second round of cavitation, less than 1% of intact cells could be observed.

### Spatial proteomics – Membrane isolation and subcellular fractionation

Subcellular particles were resolved on an iodixanol density gradient as previously described (Christoforou *et al*. 2016, Mulvey *et al*. 2017). Crude subcellular material was enriched by ultracentrifugation over a two-step iodixanol cushion (6% and 25% [w/v] in LB) for 1.5 h at 100,000 × g at 4 °C (SW40Ti rotor, Beckman Optima L-80XP). An aliquot of the supernatant, containing soluble cytoplasmic proteins, was set aside, and the visible interphase opaque bands enriched in subcellular membranes and particles were carefully collected.

The membranous material was adjusted to 30% (w/v) iodixanol using 50% iodixanol in LB and underlaid beneath a linear gradient prepared from equal volumes of 10% and 20% (w/v) iodixanol solutions that had been allowed to diffuse without disturbances at 4 °C for 6 h. Gradients were centrifuged for 12 h at 100,000 × g at 4 °C (VTi65.1 rotor, Beckman) with maximum acceleration and minimal braking, allowing isopycnic separation of membranes, organelles and other subcellular particles. The gradient was harvested into 22 equal volume fractions by piercing the ultracentrifugation tube bottom and allowing the liquid to eluate dropwise by gravity. Aliquots of each fraction were used to determine density via refractive index measurement (Eclipse Handheld Refractometer 45-02, Bellingham + Stanley) and protein concentration (Pierce™ BCA assay, ThermoFisher).

### Spatial proteomics – Peptide preparation for mass spectrometry analysis

The 22 fractions, along with an aliquot of the cytosolic fraction, were adjusted to equal volumes with water, and the pH was raised with 0.1 M triethylammonium bicarbonate (TEAB, Sigma-Aldrich). To lyse intact organelles and vesicles, Triton X-100 was added to 0.1% (v/v) and incubated at room temperature for 10 min. Proteins were then reduced with 10 mM dithiothreitol (DTT) for 1 h at 56 °C and alkylated with 25 mM iodoacetamide (IAA) for 30 min in the dark at room temperature.

To help protein precipitation, 0.02% of sodium deoxycholate was then added each fraction and incubated for 10 min at room temperature. Then, proteins were precipitated by adding trichloroacetic acid (TCA) to 10% (w/v) and incubating on ice for 20 min. Samples were centrifuged at 18,000 × g for 30 min at 4°C, supernatant was discarded and sample were centrifuged again for 5 min to get rid of all the supernatant. The pellets were washed 10% TCA, incubated on ice for 10 min and centrifuged again at 18,000 × g for 30 min at 4°C. The supernatant was discarded and the samples were centrifuged again for 5 min to get rid of all the supernatant before resuspending the pellets in 500 µl of ice-cold acetone. Pellets of precipitated proteins were disrupted by sonication in a chilled bath (3 cycles of 5 pulses 30 s ON, 30 s OFF at high power, Bioruptor Plus ultrasonic disintegrator, Diagenode) and stored at -20°C overnight. Proteins were then centrifuged at 18000 x g for 30min at 4°C, the acetone was discarded and the pellet was washed once with 90% acetone / 100mM triethylammonium bicarbonate (TEAB). Proteins were centrifuged again, supernatant were discarded carefully and the pellets were dried before being resuspended in 8 M urea / 100 mM TEAB at a concentration of around 2 µg/µl. Resuspension was aided by sonication in a chilled bath (3 cycles of 5 pulses 30 s ON, 30 s OFF at high power). Protein concentration was determined by BCA assay.

Proteins were then digested with Trypsin/Lys-C mix (Promega) resuspended in 8 M urea / 100 mM TEAB at a 1:25 enzyme-to-protein ratio for 4 h at 37 °C, diluted eightfold with 100 mM TEAB, supplemented with 0.8µg of enzyme and incubated overnight at 37 °C to complete the digestion. Samples were stored overnight at -80°C until further processing.

At this stage, following fractions were pooled together to reduce the number of overall samples and increase the amount of peptide per samples. For experiment 1, the 22 original fractions were reduced to 15 pools, with the supernatant sample by itself being the 16^th^ sample. For experiment 2, the 22 original fractions were reduced to 11 pools, with the supernatant sample by itself being the 12^th^ sample. Detail of the sample pooling is summarized in Source Data Table.

Peptide were acidified by addition of trifluoroacetic acid (TFA) 1% (v/v) prior desalting using Pierce™ peptide desalting spin columns (ThermoFisher) following the manufacturer’s guidelines. Peptides were eluted in 50% (v/v) acetonitrile / 0.1% (v/v) TFA. Peptide concentration was finally assessed using Pierce™ Quantitative Colorimetric Peptide Assay (ThermoFisher).

For experiment 1: after determining their peptide concentration, all 16 samples were dried by vacuum centrifugation. Samples were then resuspended in 100 mM TEAB and then labeled with TMT16plex isobaric tagging reagents (ThermoFisher) according to the manufacturer’s instructions. Briefly, 0,8 mg of TMT16plex reagents were brought to room temperature and dissolved in acetonitrile at a concentration of 25 µg/µl. Peptides samples were mixed with the reconstituted TMT16plex reagents at a 1:8 ratio (w/w) with isobaric tagging reagents in excess. Labelling was performed at room temperature for 1 h. Labelling was quenched with 0.3% (v/v) hydroxylamine for 15 min. All TMT-labelled samples were pooled and the combined sample was desalted using peptide desalting spin columns (ThermoFisher) and eluted in 50% (v/v) acetonitrile / 0,1% (v/v) trifluoroacetic acid prior to final drying by vacuum centrifugation before shipping to the mass spectrometry facility.

For experiments 2: after determining their peptide concentration, all 12 samples were dried by vacuum centrifugation for shipping to the mass spectrometry facility.

### Spatial proteomics – DDA mass spectrometry and data analysis for experiment 1

Peptides were pre-fractionated as described previously (Barylyuk *et al*. 2020), with minor modifications. The TMT16plex-labelled peptide samples were fractionated by high-pH reverse-phase chromatography on an Acquity UPLC BEH C18 column (2.1-mm i.d. × 150-mm; 1.7-μm particle size) with a VanGuard pre-column (2.1 × 5 mm) packed with the same resin (both from Waters) using an Acquity UPLC system equipped with an autosampler, a binary solvent manager, and a diode array detector (Waters). The following solutions for gradient elution were used: 20 mM ammonium formate in HPLC-grade water, pH 10 (Eluent A); 20 mM ammonium formate in LCMS-grade acetonitrile: HPLC-grade water 80:20 (v/v), pH 10 (Eluent B).

The dried peptide samples were resuspended in 100 μL of 5% (v/v) Eluent B in Eluent A, sonicated (5 cycles of 30 s ON, 30 s OFF, high power, Bioruptor Plus, Diagenode), spun for 10 min at 16,000 × gmax to remove any insoluble material, and the supernatants were injected onto the column equilibrated with at least 20 column volumes of 95% Eluent A: 5% Eluent B. A flow rate of 0.244 ml min-1 was maintained. The percentage of Eluent B was varied according to the following program: 5% for 10 min, 5 to 75% over 50 min, a ramp to 100% over 2 min followed by 5.5 min at 100%, switching to 5%, and equilibration for 10 min. Forty-five 1-min fractions were collected along the elution profile of the peptides (approximately from minute 10 to 55 of the program) and reduced to dryness. For the downstream LC-MS analysis, the fractions were concatenated into 15 samples by combining sets of three fractions which eluted at different time points during the gradient, e.g., fraction 1, 16, and 31, fraction 2, 17, and 32, etc.

LC-MS analyses were carried out on an Orbitrap Fusion Lumos Tribrid mass spectrometer coupled online with a Dionex Ultimate 3000 RSLCnano system (Thermo Fisher Scientific) as previously described (Barylyuk *et al*. 2020). The XCalibur v3.0.63 software was used to control the instrument parameters and operation, and record and manage the raw data. The LCMS system was operated in the positive-ion data-dependent acquisition mode with the SPS-MS3 acquisition method with a total run time of 120 min. The dried TMT16 plex-labelled fractionated peptide samples were resolubilised in an LC-MS sample loading solution (0.1% aqueous formic acid) at a concentration of approximately 1 µg/µl. Approximately 1 µg of the sample was loaded onto a micro-precolumn (C18 PepMap 100, 300 µm i.d.×5 mm, 5 µm particle size, 100 Å pore size, Thermo Fisher Scientific) with the sample loading solution for 3 min. Following the loading step, the valve was switched to the inject position, and the peptides were fractionated on an analytical Proxeon EASY-Spray column (PepMap, RSLC C18, 50 cm×75 µm i.d., 2 µm particle size, 100 Å pore size, Thermo Fisher Scientific) using a linear gradient of 2–40% (vol) acetonitrile in aqueous 0.1% formic acid applied at a flow rate of 300 nl/min for 95 min, followed by a wash step (70% acetonitrile in 0.1% aqueous formic acid for 5 min) and a re-equilibration step. Peptide ions were analysed in the Orbitrap at a resolution of 120,000 in an m/z range of 380–1500 with a maximum ion injection time of 50 ms and an AGC target of 4E5 (MS1 scan). Precursor ions with the charge states of 2–7 and the intensity above 5000 were isolated in the quadrupole set to 0.7 m/z transmission window and fragmented in the linear ion trap via collision-induced dissociation at a 35% normalised collision energy, a maximum ion accumulation time of 50 ms, and an AGC target of 1E4 (MS2 scan). The selected and fragmented precursors were dynamically excluded for 70 s. Synchronous precursor selection (SPS) was applied to co-isolate 10 MS2-fragments in the linear ion trap with an isolation window of 0.7 m/z in the range of m/z 400–1200, excluding the parent ion and the TMT reporter ion series. The SPS precursors were activated at a normalised collision energy of 65% to induce fragmentation via high-collision energy dissociation. The product ions were measured in the Orbitrap at a resolution of 50,000 in a detection range of m/z 100–500 with a maximum ion injection time of 86 ms and an AGC of 5E4 (MS3 scan).

Raw data from the 15 fractions were processed in Proteome Discoverer v3.1 (Thermo Fisher Scientific). Spectra were searched with Sequest HT against the *P. chesapeaki* predicted proteome and a universal contaminants database (Frankenfield *et al*. 2022). The search specified full tryptic cleavage with up to two missed cleavages, peptide lengths of 7–30 residues, a precursor mass tolerance of 10 ppm and a fragment mass tolerance of 0.5 Da. Carbamidomethylation of cysteine and TMTpro labelling of lysine were set as static modifications. Methionine oxidation and TMTpro labelling of peptide N-termini were set as dynamic modifications. PSMs were rescored with INFERYS (Zolg *et al*. 2025) and validated with Percolator (Kall *et al*. 2007) using a concatenated target–decoy strategy. Spectra not matched with high confidence were searched a second time with the same settings, except that peptide lengths of 4–150 residues were allowed and deamidation of asparagine and glutamine was added as a dynamic modification. These results were also validated with Percolator. PSMs and peptides were filtered at 1% FDR, and only high-confidence peptides were retained. Proteins were grouped under the strict parsimony principle and filtered at 1% FDR.

TMTpro reporter ions were quantified from SPS-MS3 spectra using an integration tolerance of 20 ppm and the most confident centroid. Reporter ion intensities were corrected for isotopic impurities using the manufacturer’s correction factors, and signal-to-noise values were used as abundances. Quantification used only unique peptides, with uniqueness defined at the level of protein groups.

The PSM-level output from Proteome Discoverer (v3.1) was imported into R and analysed using the MSnbase (v2.30.1) and pRoloc (v1.44.1) packages from Bioconductor. PSMs were aggregated directly into protein groups using MSnbase::combineFeatures. The PSM-level output was filtered to retain only unique, unambiguous matches assigned to a single protein group (excluding contaminants), with rank 1 peptides, ≤50% precursor isolation interference, ≥50% matched SPS precursor ions and an average reporter ion signal-to-noise ratio ≥5. PSMs with missing reporter ion values were removed if alternative PSMs with complete quantitation existed for the same peptide, or if more than four values across TMT127N–TMT132C were missing. Remaining missing values were imputed using the hot-deck ‘knn’ method implemented in MSnbase::impute. Reporter ion intensities were then corrected for differences in labelled peptide amount, rescaled by sample-loading correction, and normalised to their sum across channels to reduce intensity variance. Row-sum-normalised abundances for each protein group were summarised to protein-level values using median TMT reporter intensities. Contaminants were excluded and proteins with complete abundance profiles across the 16plex dataset were retained (8,272 protein groups) for downstream analysis.

### Spatial proteomics – DIA mass spectrometry and data analysis for experiment 2

For experiment 2, the mass spectrometry procedure followed an already published pipeline (McCaskie *et al*. 2025). The proteomics data were acquired using a timsTOF HT mass spectrometer (Bruker Daltonics, Bremen, Germany) coupled with a nanoElute 2 UHPLC system (Bruker Daltonics). Peptides were loaded onto a PepMap Neo trap column (300 µm x 5 mm, 5 µm particle size, Thermo Scientific) and separated on a PepSep analytical column (150 mm x 150 μm, 1.5 μm C18, Bruker Daltonics) using a 36-min non-linear gradient consisting of 5%–17% solvent B over 21 min at a flow rate of 900 nL/min, followed by an increase to 26% for 7 min, 37% for 2 min, 85% for 1 min, and 85% kept until 36 min. The mobile phases comprised 0.1% FA in water as solvent A and 0.1% FA in ACN as solvent B. The eluates were ionised using a Captive Spray source via a ZDV Sprayer emitter (20 µm, Bruker Daltonics). The mass spectrometer was set to dia-PASEF scan mode spanning 100–1700 m/z in positive ion mode. The ion mobility (IM) range was set to 0.85–1.23 1/K0 [V s/cm2], and both the ramp time and the accumulation time was set to 100 ms, corresponding to a ramp rate of 9.42 Hz. The variable collision energy was applied depending on the IM, ranging from 20 eV at 0.60 1/K0 to 59 eV at 1.6 1/K0. The dia-PASEF windows were consisted by three divided IM windows with a variable mass range of 300–1,200 Da, corresponding to an estimated cycle time of 1.17 s.

Raw timsTOF DIA data were processed with DIA-NN v2.1.0 as reported previously in the “Quantitative proteomics – Data analysis” section.

The DIA-NN parquet output file was imported into R, and data pre-processing involved the removal of contaminants (cRAP) and ambiguous protein groups, quality control filtering at 1% FDR (Q.Value, PG.Q.Value and Lib.PG.Q.Value < 0.01), and missing value filtration with respect to missingness within a fraction (column) and across the separation profile (row). Fractions with missing data for over 70% of precursors were removed, and precursors detected in fewer than four of the twelve fractions were removed from downstream analysis. Missing values were classified by fraction position: values missing in the two outermost fractions (pool 1, dense/ribosomal; pool 12, cytosolic) were treated as missing not at random (MNAR), while values missing across the ten gradient fractions (pools 2–11) were treated as missing at random (MAR). MNAR values were imputed using the global minimum intensity, and MAR values were imputed using k-nearest-neighbours (k = 10; impute::impute.knn), with precursors missing more than 80% of their gradient values imputed using the local minimum instead. Precursors were sum normalised across fractions before aggregation to protein level by median summarisation, retaining only proteins supported by at least two precursors. Overall, 8928 protein groups were retained for downstream analysis.

### Spatial proteomics – Data aggregation

Protein-level MSnSets from the TMT-hyperLOPIT and DIA-LOP experiments were re-normalised to equal row sums and combined into a single MSnSet using BiocGenerics::combine, pooling the fraction profiles from both platforms for each protein. Proteins with incomplete quantitative profiles, including those not identified in both datasets, were removed (MSnbase::filterNA), retaining only proteins with complete profiles across all fractions of the combined dataset. In total, 6907 proteins were retained at this stage.

### Spatial proteomics – Unsupervised clustering HDBSCAN analysis

Unsupervised clustering of proteins was performed on the normalized abundance data using the HDBSCAN algorithm (Campello *et al*. 2013) available through the Python library hdbscan (https://hdbscan.readthedocs.io/en/latest/index.html). We used the distance to the 6th nearest neighbor to define the core distance for each protein (min_samples = 6) and allowed a minimum of 6 proteins per cluster (min_cluster_size = 6). Flat clusters from the cluster tree hierarchy were selected using ‘leaf’. All other parameters were kept at default values.

### Spatial proteomics – SVM assignments

For the t-SNE projection, principal component analysis (PCA) was performed on the data, retaining the minimum number of principal components explaining ≥99% of cumulative variance. These principal components were filtered and embedding into two dimensions was performed, using a perplexity value of 50 for a maximum of 5,000 iterations. This output produced x and y coordinates for each protein, which were recorded and used to produce a two-dimensional map.

For supervised machine learning classification of protein locations, a set of 461 manually curated marker proteins defining 24 subcellular classes was compiled using previously published localisation data in orthologous proteins, orthologous proteins used as markers in already published LOPIT datasets, or proteins with distinctive organellar domains. The full marker list and rational for their selection is compiled in Source Data Table. Marker selection also required consistency of abundance distribution profiles with other known members of each compartment within the LOPIT data.

Subcellular protein localisation was inferred using supervised machine learning with Support Vector Machines (SVMs) deployed through the pRoloc package in R using a radial basis function kernel. Our marker proteins were used to train the classifier. To optimise the performance of the SVM model, a grid search was conducted across multiple combinations of cost and sigma parameters, repeated over 100 iterations. The optimal parameter set was selected based on the highest mean F1 score across these cross-validation rounds. Following optimisation, the final model was trained on the full marker set and SVM localisation scores were generated for all proteins in the dataset. These scores were then converted to class labels by thresholding on the median SVM score per protein. To improve classification specificity and reduce false positive assignments, thresholds for some subcellular classes were manually refined beyond this baseline: 40S Ribosome (0.41), 20S Ribosome (0.27), Cytosol 2 (0.3115), Cytosol 2 (0.3115), Endoplasmic Reticulum 1 (0.35), Endoplasmic Reticulum 2 (0.305), Flagellum-Microtubule 1 (0.306), Flagellum-Microtubule 2 (0.351), Flagellum-Microtubule 3 (0.377), Flagellum-Microtubule 4 (0.35), Golgi apparatus (0.34), UZC1 (0.331), UZC4 (0.3252), Lysosome (0.3421), Mitochondria-Soluble (0.2907), Mitochondria-Membrane (0.3435), Mitoribosome (0.3923), IPP biosynthesis (0.203) and Nucleus 1 (0.56). These adjustments were guided by visual inspection of SVM score distributions and comparison with existing biological knowledge. Proteins above the threshold were assigned to a subcellular compartment and those below the threshold were labelled as unknown. The full spatial proteomics dataset is available in Source Data Table.

### Additional data - Protein features InterProScan, signal peptide, transmembrane domains and GPI anchor prediction

Functional annotation of the *P. chesapeaki* proteins was carried out employing InterProScan v5.50-84.0 (Jones *et al*. 2014). Transmembrane domains and signal peptides were predicted using TMHMM v2.0 and SignalP v4; these programs were run as part of InterProScan. GPI-anchored proteins were predicted using NetGPI v1.1 (Gíslason *et al*. 2021).

### Additional data - Evolutionary origin of proteins and orthology with *T. gondii* / *P. falciparum*

The genome-derived proteome of *P. chesapeaki*, plus those of 39 organisms in the Alveolate clade were preprocessed with OrthoPrep v0.0.1 (https://github.com/vflorelo/orthoprep). Clusters of orthologous genes were detected with OrthoFinder v2.5.5 (Emms and Kelly 2019) from the pre-processed proteomes. A species tree was constructed from 296 single-copy orthologues present in all 41 datasets, briefly, multiple sequence alignments were constructed using mafft v7.475 (Nakamura *et al*. 2018) and trimmed using CIAlign v1.1.0 (Tumescheit *et al*. 2022). Phylogenetic trees for each orthogroup were inferred with iqtree2 v2.2.2.6 (Minh *et al*. 2020) using 10,000 ultra fast bootstrap replicates, a suitable substitution model was empirically determined for each alignment. The final species tree was constructed using ASTER v1.16 (Zhang and Mirarab 2022). The resulting tree was used as a reference for OrthoCode v0.0.1 (https://github.com/vflorelo/orthocode) to assess the most likely origin of the *P. chesapeaki* proteins based on a presence/absence matrix representing the detected orthogroups and their distribution in the 41 datasets.

### Additional data - Positive selection (dN/dS)

Positive selection was measured in 23,726 genes of *P. chesapeaki*; such genes were distributed in 10,908 orthogroups present in *P. chesapeaki* and at least another *Perkinsus* species. Multiple amino-acid sequence alignments for each orthogroup were built with mafft, we then used pal2nal (Suyama *et al*. 2006) to generate codon alignments using the nucleotide sequences as a template and the amino-acid sequence alignments as a guide. Phylogenetic trees for each group of orthologous genes were built with iqtree2. Average dN/dS ratios were calculated from the codon alignments and the phylogenetic trees using PAML v4.10.6 (Yang 2007) assuming heterogeneous pressure across branches of a tree but homogeneous across codons (model=2, NSites=0).

### Custom antibody production

The custom rabbit polyclonal antibodies against CAMPCHE_112043 (Astacin) was raised against the unique synthetic peptide SENDQVAVSGEKDWTIKDRE (residues 103–122). Peptides were conjugated to KLH, by ThermoFisher Scientific (Custom Antibody Service) using their standard 90-day immunization protocol in two New Zealand White rabbits per target proteins. Pre-immune and final bleed (post-immunisation) serum were used in parallel and at identical concentrations.

### Western Blot

Pelleted cells were resuspended and lysed in 1X NuPAGE LDS sample buffer (Invitrogen, NP0007) diluted in PBS and supplemented with DTT at a final concentration of 50mM. The samples were denatured at 95°C for 10 min. Proteins were resolved by SDS-PAGE using Bolt 4–12% Bis-Tris Plus WedgeWell gels (Invitrogen, NW04122) and electrotransferred to 0.2 µm pore size nitrocellulose membranes (Bio-Rad, #140-4270) using a Trans-Blot Turbo Transfer system (Bio-Rad, #1704150EDU) and pre-logged “High MW” program. The membranes were stained with 1X Ponceau S for 30 min. Excess stain was washed using MilliQ water before image acquisition on a ChemiDoc MP + imaging system (BioRad). Membranes were cut into strips before Ponceau S was washed away using TBS containing 0.05% (w/v) Tween 20 (TBS-T). The membranes were then blocked with 5% (w/v) non-fat dry milk in TBS-T for at least 1 hour. Membranes were then probed with primary antibodies diluted (1:2000) in 5% milk-TBS-T for 2-3 hours at room temperature. Membranes were washed three times in TBS-T for a total of 30 min. Membranes were then incubated with the peroxidase-fused secondary antibody diluted (1:3000) in 5% milk-TBS-T for 1 hour at room temperature. After three more washes in TBS-T, the membranes were imaged via chemiluminescence detection using SuperSignal West Pico substrate (Thermo Scientific) on a ChemiDoc MP + imaging system (BioRad). When comparing pre- and post-immunisation serum, both membranes were imaged at the same time to ensure equal exposure.

### Indirect Immunofluorescence assay

Parasites were first pelleted at 1500 x g for 5 min. The supernatant was carefully discarded, and the pellet was gently resuspended in a temperature-equilibrated fixation mix composed of 4% paraformaldehyde – 0.1% Glutaraldehyde in sorbitol 10% (v/v) and incubated 10min at room temperature. Cells were then pelleted at 2000 x g for 2 min, the fixation solution was discarded, and the pellet was gently resuspended in a permeabilization solution composed of 0.1% Triton X-100 in sorbitol 10% (v/v) and incubated at room temperature for 20 min on a roller mixer. Cells were then pelleted at 2000 x g for 2 min and the permeabilization solution was discarded and replaced by PBS. At this point the fixed and permeabilised cell could be stored at 4°C until further processing. Cells were then pelleted at 2000 x g for 2 min, supernatant was discarded and cell pellet was gently resuspended in a PBS-BSA 2% (w/v) solution containing serum (dilution 1:1000) and incubated for 1-3 hours on a roller mixer. Cells were then washed once with PBS before incubation in a PBS-BSA 2% (w/v) solution containing secondary antibodies (dilution 1:3000) for 1-2 hours in the dark on a roller mixer. Cells were washed once in PBS before being placed in a P24 well plate containing Poly-D-lysine coated coverslips. Cells were pelleted onto the coverslips at 2000 x g for 5 min before being mounted on a glass slide with a drop of Fluoromount-G with DAPI (Invitrogen, #00-4959-52). Images were acquired using a Nikon Eclipse Ti wide-field microscope with a Nikon objective lens (Plan APO, 100×/1.45 oil) and a Hamamatsu C11440, ORCA Flash 4.0 camera.

### Exploring the UZC composition – Orthology search with *T. gondii* and *P. falciparum*

The same OrthoFinder output from the “evolutionary origin” search was used to detect homologues between *P. chesapeaki* and *Toxoplasma gondii* or *Plasmodium falciparum*. When a query was associated with several potential orthologues, the one with highest bit score was selected as genuine orthologue. Functional annotations for *Toxoplasma* and *Plasmodium* proteins were retrieved from VEuPathDB (Alvarez-Jarreta *et al*. 2024).

### Exploring the UZC composition – AlphaFold prediction and Foldseek search

We performed structural modelling using AlphaFold3 (Abramson *et al*. 2024) on the proteins detected in the four UZCs. We used five seeds per query and only the top models were selected for each protein. The structures obtained with AlphaFold3 were used as queries to conduct structural-similarity searches against the Alphafold/Proteome, Alphafold/Swiss-Prot and PDB databases using Foldseek v10 (van Kempen *et al*. 2024). To assess the structural similarity, we used the TM-Score produced by Foldseek. For assessment of consensus fold, Claude Opus 5.5 (Anthropic) was initially used to parse through the raw Foldseek output of proteins with high and moderate confidence and give a first assessment, which was then checked and corrected manually. All relevant source data are available in Source Data Table.

---

**Supplementary Figure 1.**
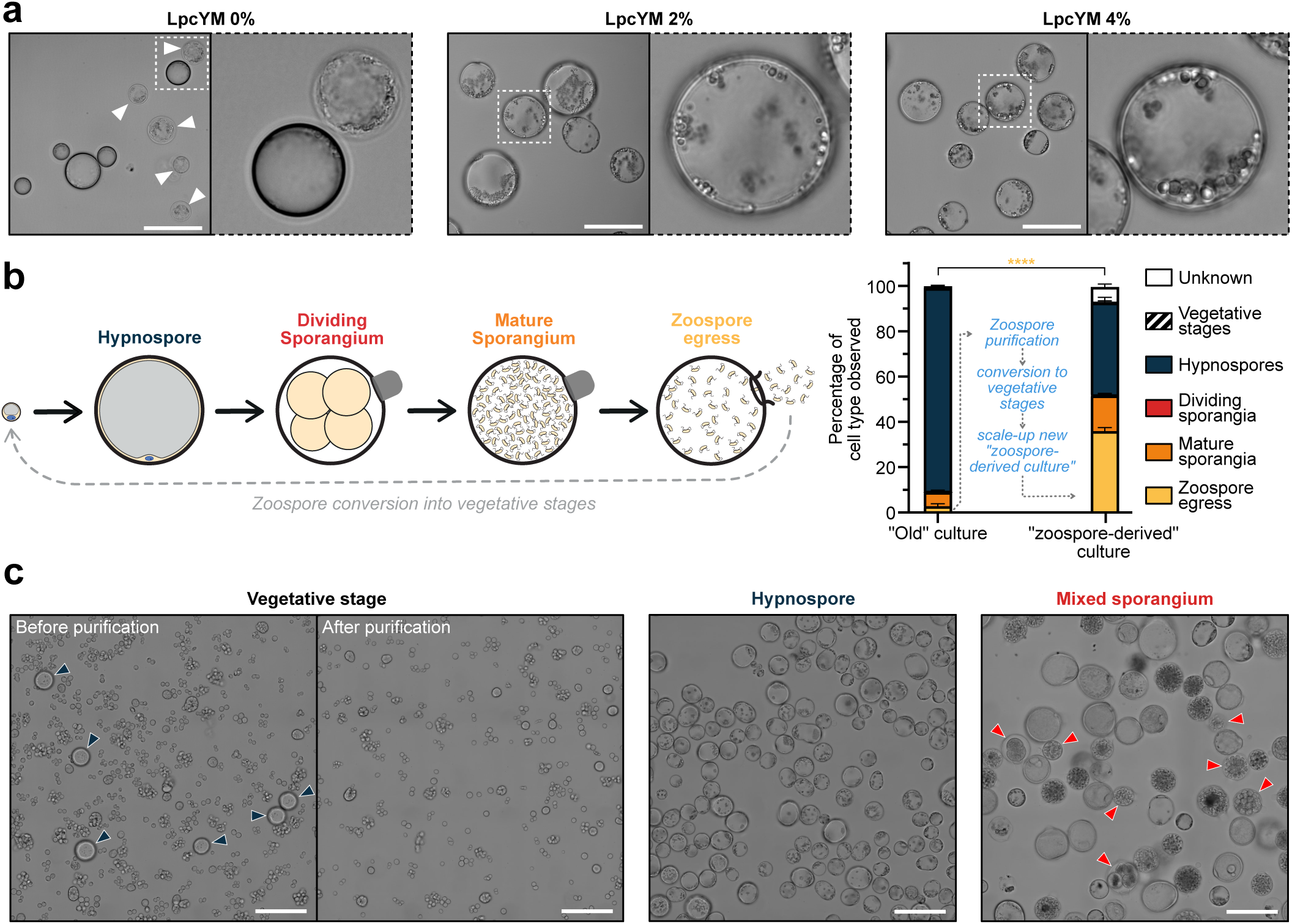
**a** - Representative brightfield images of hypnospore formed by incubation in LpcYM (0-2-4%) for 48h. White arrowheads point to lysed cells. Scale bars = 50 µm. **b** - Quantified rescue of zoosporulation efficiency using zoospore-derived cultures. Purified zoospores can convert back to vegetative stages in vitro after few days undisturbed, allowing the start of new growing cultures derived from purified zoospores (left schematic). Mean ± SD of three independent experiments are presented. Unpaired Welch’s t-test (p < 0.0001) on the “zoospore egress” fraction was performed. **c** - Representative brightfield images of vegetative stages before and after sized-based purification (left), hypnospores sample after 48h in LpcYM 2% (centre), and mixed sporangium population at day 3 post-induction where red arrowheads point to actively dividing sporangia (right). Scale bars = 100 µm.

**Supplementary Figure 2.**
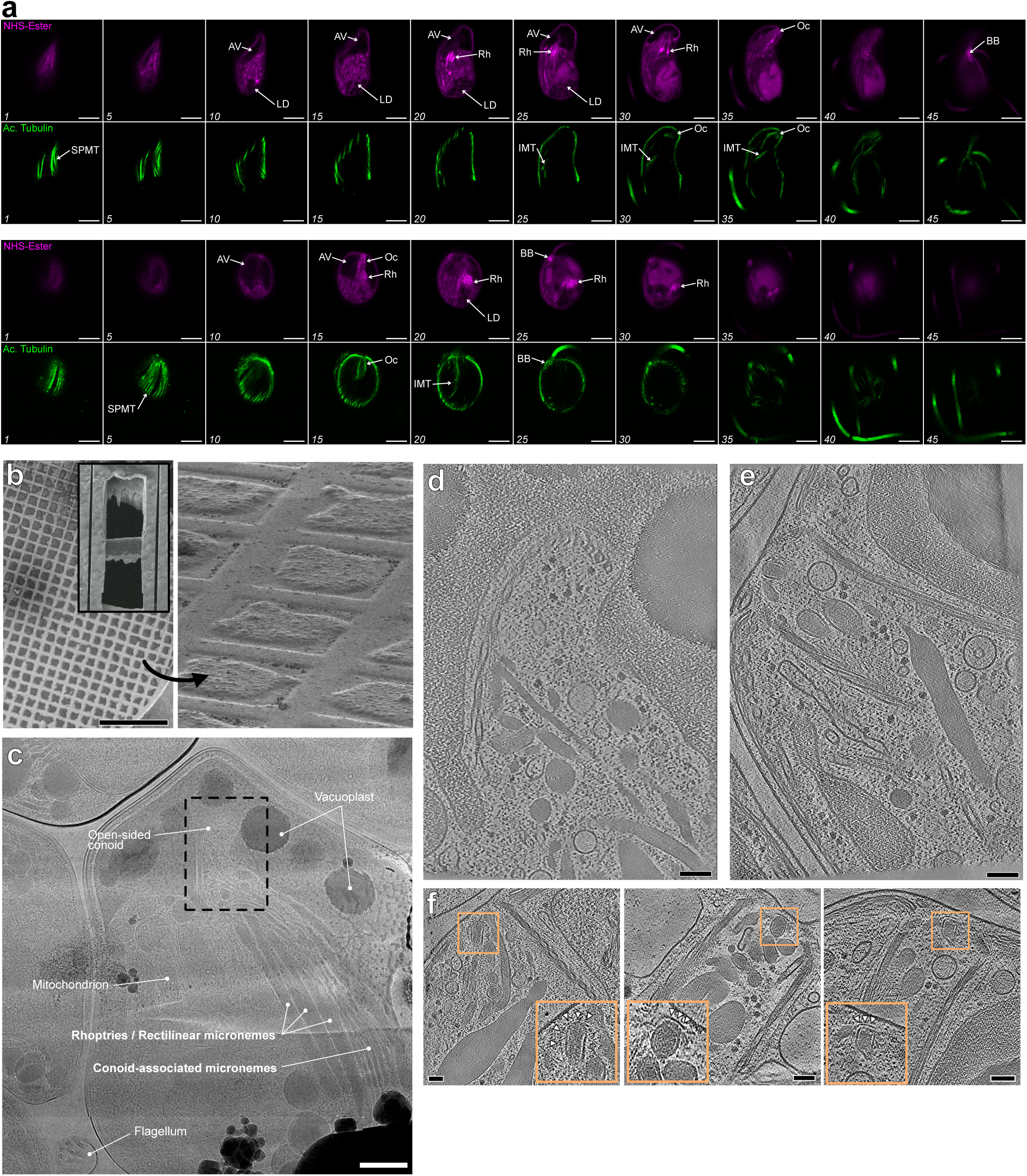
**a** - Individual slices (indicated at the bottom left of each picture) of U-ExM of zoospore stained with NHS-Ester and an anti-acetylated tubulin antibody. Scale bars = 5 µm. AV = anterior vacuole; BB = basal body; IMT = intracellular microtubules; LD = lipid droplet; Oc = open-sided conoid; Rh = rhoptries; SPMT = subpellicular microtubules. **b** - SEM image (left) and ion beam image (right) showing lawn of cells on an EM grid. Scale bar = 500 µm. Insert shows SEM image of example lamella. **c** - Low magnification TEM micrograph of a lamella. Black dotted rectangle shows position of tomogram in panel **d**. Scale bar = 500 nm. d - Slice through raw tomogram from Fig. 3d. Scale bar = 100 nm. **e** - Slice through raw tomogram from Fig. 3e. Scale bar = 100 nm. **f** - Additional tomograms showing the apical vesicle inside the open-sided conoid. Inserts show close up of the area highlighted in orange and white arrows highlight associated densities. Scale bar = 100 nm.

**Supplementary Figure 3.**
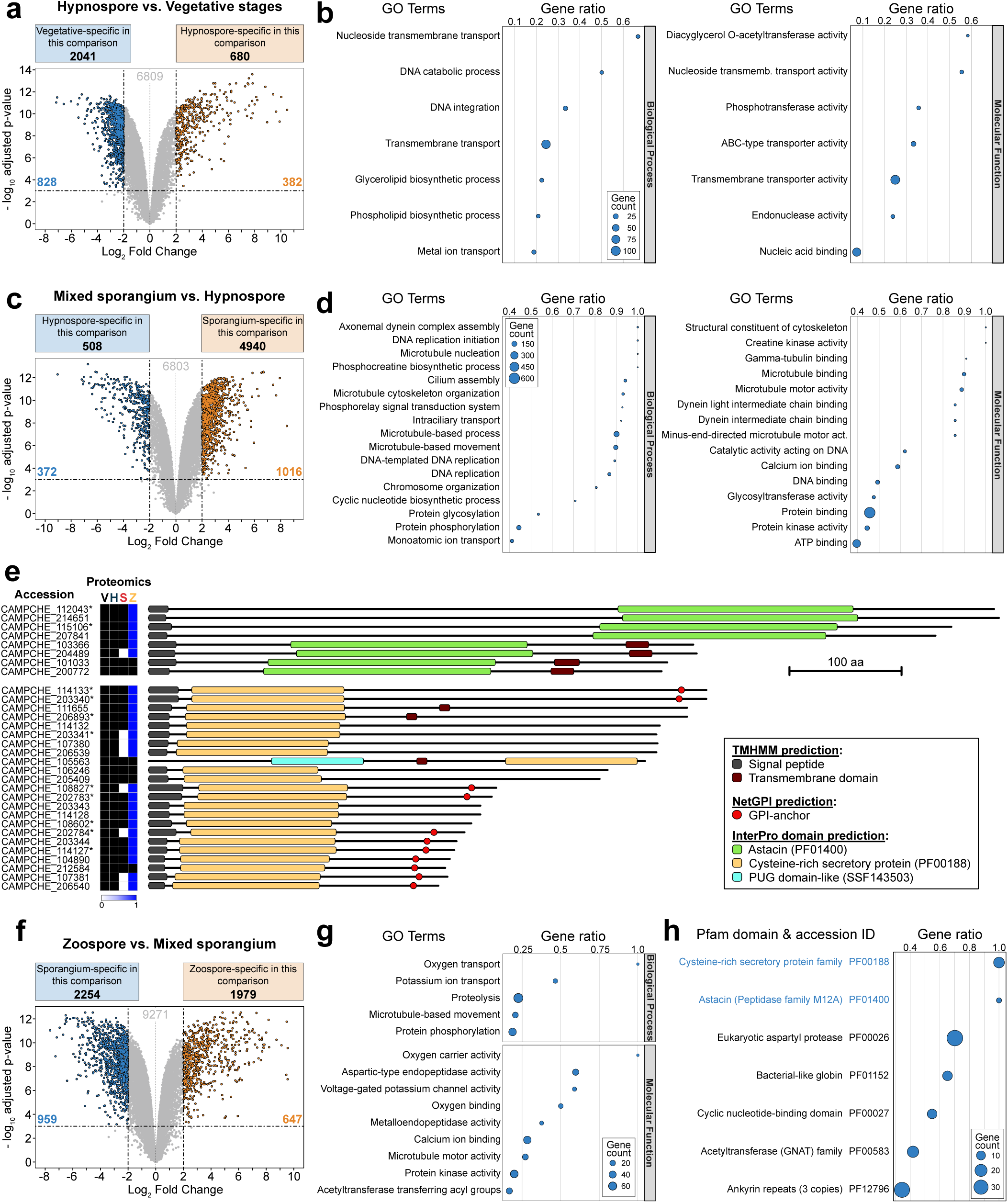
**a, c, f** - Volcano plots for the hypnospore versus vegetative (**a**), mixed sporangium versus hypnospore (**c**) and zoospore versus mixed sporangium (**f**) comparisons. In each, the number of significantly upregulated proteins in the first stage is indicated in orange, the number of significantly downregulated proteins in blue, and grey represents genes with no significant difference above 4-fold changes. The number of stage-specific proteins found in one stage but not the other is indicated above the plot. **b, d, g** - Bubble plots of GO enriched terms for hypnospore (**b**, versus vegetative), mixed sporangium (**d**, versus hypnospore) and zoospore (**g**, versus mixed sporangium) signature proteins. **e** - Schematic of all astacins (top) or cysteine-rich secretory (CAP) proteins encoded in *P. chesapeaki* genome (bottom). Accession numbers and expression levels from the quantitative proteomics analysis are displayed. Asterisk note proteins for which the sequence was manually corrected. Black = not detected; Color white to blue = relative expression level per proteins. V = vegetative stages; H = hypnospore; S = mixed sporangium; Z = zoospore. H- Bubble plot of Pfam enriched domains for zoospore signature proteins in the zoospore versus mixed sporangium comparison. In b, d, g and h the x-axis represents the proportion of enrichment and bubble size indicates the number of genes for each term.

**Supplementary Figure 4.**
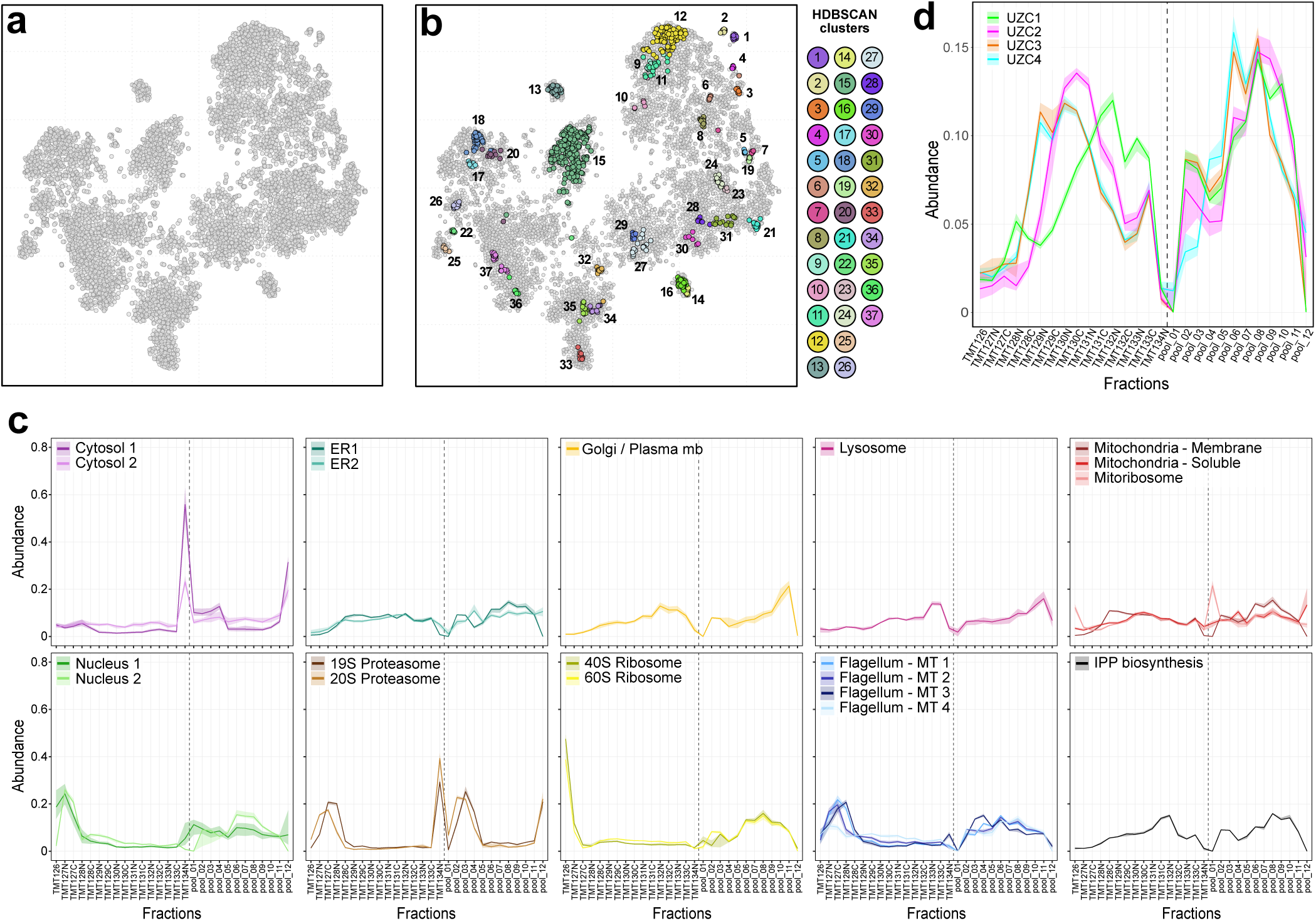
a. - 2-dimension projection of the abundance for the 6907 proteins across all 28 fractions. t-distributed stochastic neighbour embedding (t-SNE) was used for dimensionality reduction. **b** - Unsupervised HDBSCAN-identified clusters plotted on the t-SNE projection. **c** - Abundance profiles of marker proteins for canonical compartments across all 28 fractions of the combined dataset. Solid lines show the median relative abundance and shaded areas show the interquartile range (25th-75th percentile). The dashed line marks the boundary between the fractions of experiment 1 and experiment 2. **d** - Abundance profiles of the four UZCs marker proteins across all fractions of the combined dataset.

**Supplementary Figure 5.**
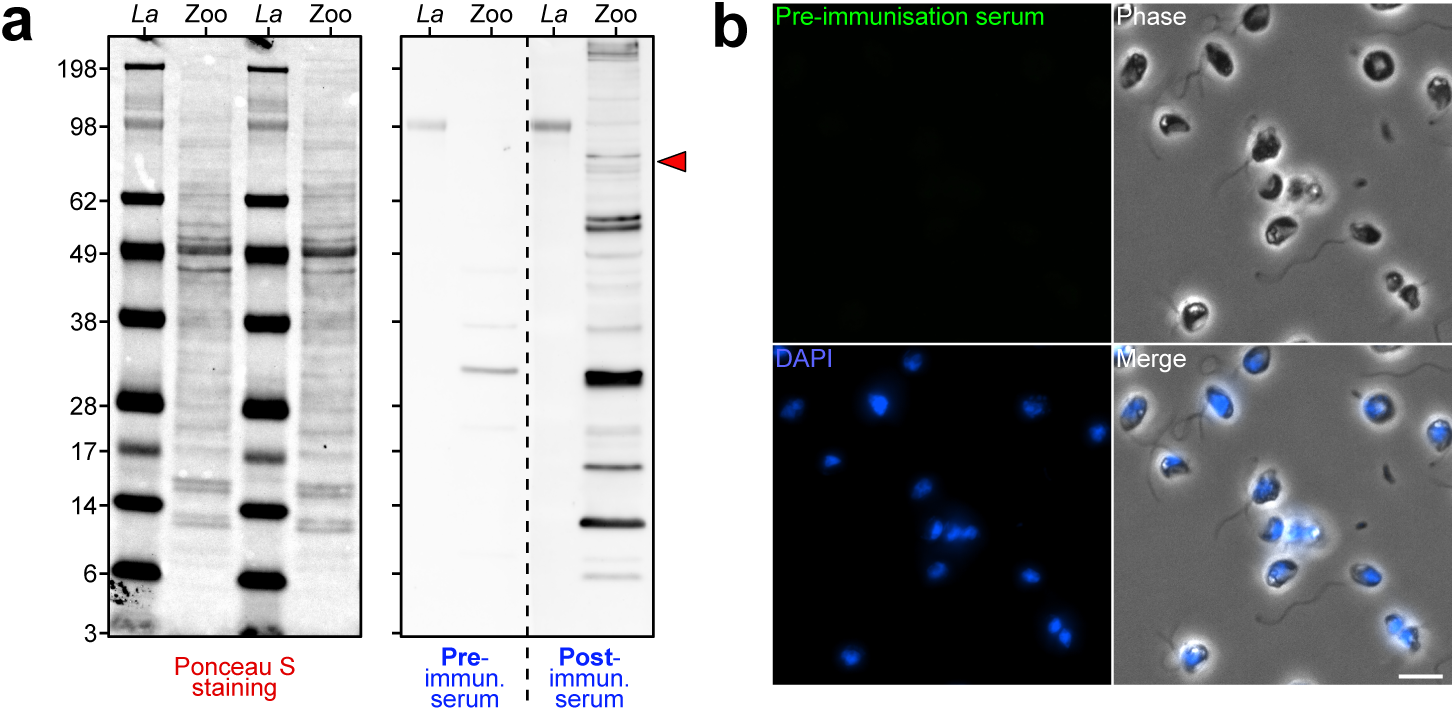
**a**-Western blot using pre- and post-immunisation serum raised against an astacin specific peptide on zoospore lysates. Ponceau S staining is used to verify equal loading. Molecular weight is expressed in kDa. La = molecular weight ladder. Zoo = zoospore lysate. Red arrowhead indicate the predicted full-length size of the antibody target (80kDa). **b** - Indirect immunofluorescence assay on zoospores with pre-immunisation serum. Scale bar = 5 µm.

**Supplementary Figure 6.**
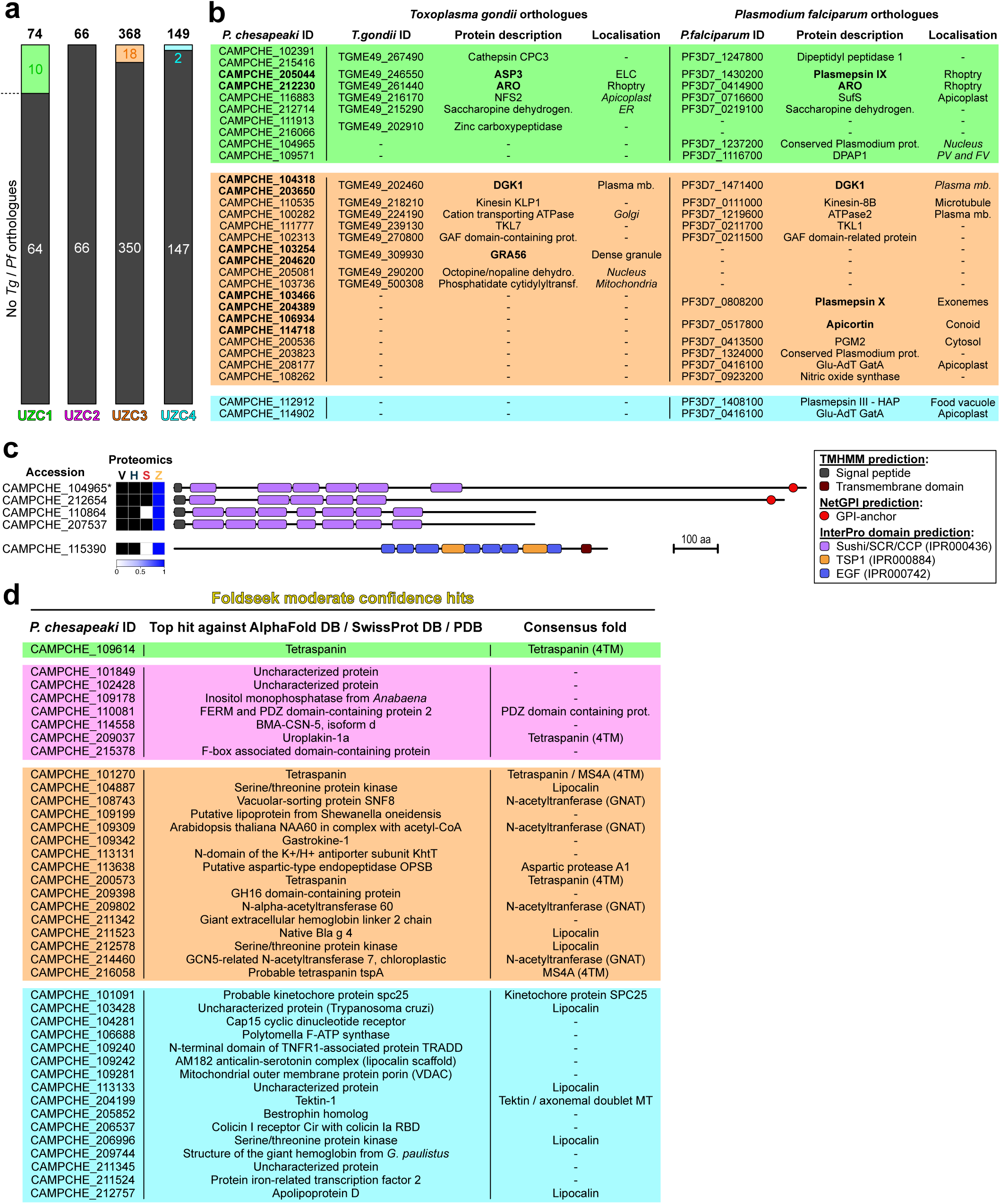
**a**-Number of UZCs proteins with predicted *Toxoplasma gondii* / *Plasmodium falciparum* orthologues. **b** - List of the *Toxoplasma*/*Plasmodium* orthologues found in the UZCs. Accession number, protein description/name and localisation are presented. Experimentally assessed localisation is indicated when available. Predicted localisation by spatial proteomics is indicated in italic. **c** - Schematic of *P. chesapeaki* proteins displaying only Sushi/SCR/CCP domains (top) or a combination of Thrombospondin 1 (TSP1) and EGF domains (bottom). Accession numbers and expression levels from the quantitative proteomics analysis are found on the left. Black = not detected; Color white to blue = relative expression level per proteins. V = vegetative stages; H = hypnospore; S = mixed sporangium; Z = zoospore. **d** - List of the Foldseek moderate confidence structural matches.

